# Efficient exact stochastic simulation of large biochemical networks and rule-based models on CPUs and GPUs

**DOI:** 10.64898/2026.12.15.772956

**Authors:** Robin P. Danko, Achyudhan R. Kutuva, James R. Faeder

## Abstract

Gillespie’s stochastic simulation algorithm (SSA) models cell signalling at low copy numbers, where molecular noise matters. Fitting single-cell data and sampling rare events require large trajectory ensembles whose cost grows with network size. Combinatorial complex formation in rule-based models often generates tens of thousands of reactions or networks too large to enumerate. Network-based simulators keep per-trajectory states growing with network size, limiting graphics processing unit (GPU) concurrency, whereas network-free simulators perform graph operations at every event. We present ezgillespz, an engine that accelerates exact network-based and network-free simulation through three core elements. First, a compact state stores partial propensities only for present species, so memory and work follow present species. Second, 64-bit fixed-point arithmetic exceeds double-precision choice accuracy at consumer-GPU speed without hardware double precision, running natively on NVIDIA CUDA and Apple Metal GPUs while reproducing CPU trajectories identically across platforms. Third, for rule-based models, including ungeneratable networks, a rule-level kernel computes rates over species counts and fills a shared dictionary on the fly, restricting graph operations to unseen species and reactant pairs. Past the gel point of aggregating systems, a graph store tracks molecules and bonds directly. Across BioNetGen and Systems Biology Markup Language (SBML) networks, CPU throughput stays nearly flat with network size, outpacing pSSAlib, bngsim, COPASI, libRoadRunner and JumpProcesses over tenfold on the largest networks. GPUs multiply that throughput 2–5 times on Apple Silicon and 3–71 times on NVIDIA GPUs, exceeding 10 billion events per second on both platforms. On network-free BioNetGen and Kappa benchmarks, the rule-level kernel beats NFsim, KaSim and RuleMonkey by geometric means of 36–224 times on CPU and 237– 1,015 times on GPU. In aggregating systems, the graph store outperforms NFsim on CPU and by 7–48 times on GPU. Large exact ensembles thus become practical for large networks and combinatorially complex models.

## 1 Introduction

Many of the molecules that carry signals in a cell are present in small numbers, so the random timing of individual reactions makes cellular responses noisy. The state probabilities of such a system obey the chemical master equation (CME), which can rarely be solved directly for biological models. Gillespie (1977) showed that the CME process can instead be sampled one reaction event at a time. Each reaction *j* has a propensity *a_j_*, its rate constant times the number of combinations of its reactant molecules; the waiting time to the next event is drawn from an exponential distribution of rate *a_0_ = Σ_j_ a_j_*, and reaction *j* is chosen with probability *a_j_/a*_0_. The resulting stochastic simulation algorithm (SSA) has no time step and introduces only statistical error.

Computing distributions of molecule counts, fitting rate constants to single-cell data and estimating rare-event frequencies all require ensembles of thousands to millions of independent trajectories. The cost of each trajectory generally grows with the size of the reaction network, and mechanistic signalling models already span hundreds of species and thousands of reactions even when they omit most protein complexes: the pan-cancer pathway model of Fröhlich et al. (2018) has more than 1,200 species and 2,600 reactions, and the models of Bouhaddou et al. (2018) and Erdem et al. (2022), of similar scope, were built to explain single-cell heterogeneity in drug and growth-factor responses. Because signalling proteins carry multiple binding and modification sites, accounting for the complexes they can form causes the number of distinct species to grow combinatorially, a problem known as combinatorial complexity (Hlavacek et al., 2003).

Rule-based modelling describes such systems by local molecular interactions rather than explicit species lists (Hlavacek et al., 2003, 2006). Each molecule is represented as a set of binding and modification sites, and a rule names only the sites on which an interaction depends, much as a reaction in organic chemistry omits non-participating parts of a molecule. BioNetGen (Blinov et al., 2004; Faeder et al., 2009), Kappa (Danos and Laneve, 2004; Boutillier et al., 2018) and Simmune (Meier-Schellersheim et al., 2006; Angermann et al., 2012) implement this approach. Rules can either be expanded into a reaction network for network-based SSA simulation or applied directly to molecules by network-free methods. Consider the early Fc*ε*RI signalling model of Faeder et al. (2003), whose rules generate 354 species and 3,680 reactions. Treating the receptor’s two *γ* chains as independent expands the network to 3,744 species and 58,276 reactions from 22 rules (Fc*ε*RI-*γ*) (Sneddon et al., 2011; Gupta and Mendes, 2018). For other models, such as early T-cell receptor signalling (Chylek et al., 2014), the network is too large for BioNetGen to generate at all, so simulation must proceed without a pre-generated network.

Once a network is generated, reaction-centered SSA formulations reduce search and update costs with sum trees and dependency graphs (Mauch and Stalzer, 2011), but on large rule-derived networks a single event still alters many reaction propensities (1,104.5 on average for Fc*ε*RI-*γ*). Ramaswamy et al. (2009) reduced this cost through partial-propensity methods, which group propensities by reactant species so an event updates only the groups of species whose counts changed and their partners. Across 13 simulators on rule-derived networks, Gupta and Mendes (2018) found the sorting partial-propensity direct method (SPDM) of pSSAlib (Ostrenko et al., 2017) fastest at large molecule numbers and long times. Partial-propensity methods, however, still store arrays spanning every species in the network, even though a trajectory of Fc*ε*RI-*γ* holds only about 27 of its 3,744 species at once. Such sparsity is a common dynamical property of signalling models, in which variation in protein abundances and rate constants restricts network flow to a small fraction of the combinatorially possible complexes (Faeder et al., 2005), although models with unconstrained binding can still drift continually through distinct large complexes (Deeds et al., 2012). Memory per trajectory and scanning work thus still grow with network size, even when each trajectory populates few species.

Network-free methods avoid network generation by applying rules directly to the molecules present (Danos et al., 2007; Yang et al., 2008; Colvin et al., 2010; Sneddon et al., 2011). Simulators such as NFsim (Sneddon et al., 2011) represent every molecule and bond individually and perform graph pattern-matching after each event. Although their cost per event is theoretically constant in molecule number absent large aggregates (Hogg et al., 2014), in practice per-event time can rise more than twofold as molecule counts grow even at fixed concentrations (Section 4.3, Supplementary Section S5.12), and memory scales linearly with the number of molecules (Hogg et al., 2014). Hybrid particle/population simulation (Hogg et al., 2014) treats modeller-selected species as population counts to save memory but ran in about the same time as NFsim and has seen little use. On-the-fly generation instead treats all species as populations and expands all reactions of each newly populated species (Faulon and Sault, 2001; Lok and Brent, 2005; Faeder et al., 2009), so per-event cost grows with the discovered network. Which representation performs best thus depends on how often a simulation encounters a species it has not seen before: rarely once under way in many signalling models, but at nearly every event in aggregating systems (Section 4).

Because trajectories are independent, graphics processing units (GPUs) can run tens of thousands of them in parallel by assigning one thread per trajectory. Li and Petzold (2010) ran 40,000 single-precision trajectories about 200 times faster than one CPU core, meaning each GPU thread ran about 200 times slower than a CPU core and the net gain depended entirely on concurrency. Subsequent thread-per-trajectory GPU simulators have been demonstrated only on small networks: PySB’s GPU_SSA (Pino et al., 2020) up to 70 reactions, while Köster et al. (2022) estimated that two CPU cores would outrun every GPU variant at 288 reactions. Komarov and D’Souza (2012) simulated a synthetic 50,000-reaction network on a GPU, but dedicated a 32-thread warp to each trajectory. Two hardware properties explain these limits. First, per-trajectory memory restricts how many trajectories fit in GPU memory (Neri and Mestivier, 2014): a reaction-centered state for Fc*ε*RI-*γ* takes 479 KB per trajectory, so 6.9 GB free on an 8 GB GPU holds fewer than 16,000 trajectories. Second, double-precision arithmetic is slow on consumer NVIDIA GPUs and absent altogether from Apple GPUs and many integrated accelerators, tying exact GPU simulation to CUDA workstations or forcing single precision, which resolves only about 2*^−^*^24^ of the total propensity and biases or misses rare reactions such as gene-state switching (Section 3.2). Finally, no existing network-free simulator runs the exact SSA on a GPU; the closest, ML-Force (Köster et al., 2019), advances particles in fixed time steps and therefore approximates the SSA. Exact simulation of models whose networks cannot be generated has thus remained confined to CPUs.

In this paper we describe ezgillespz, a simulation engine that combines three core elements to speed up exact simulation on CPUs and GPUs across a wide range of network sizes, with both network-based and network-free methods. The first is a compact state built on the partial-propensity method of Ramaswamy et al. (2009), which holds partial propensities only for the species present in a trajectory and enumerates them with a bitmap, so that its size and work per event follow the species the trajectory holds, whatever the size of the network. The second is fixed-point arithmetic, in which every propensity is a 64-bit integer. Sums and updates over millions of events then carry no rounding error, reactions are chosen more precisely than in double precision at consumer-GPU speed, and because integer operations require no hardware double precision, both NVIDIA CUDA and Apple Metal GPUs reproduce CPU trajectories bit for bit from the same seed. The third is a single dictionary of species, and of the reactions among them, that every trajectory of an ensemble shares. For a network that can be generated, from BioNetGen or in the Systems Biology Markup Language (SBML) (Hucka et al., 2003), the dictionary is the network itself, and the first two elements make up the *compact kernel* of the ezgillespz engine. For a rule-based model, whether or not its network can be generated, a *rule-level kernel* fills the dictionary on the fly, identifying each species and reacting combination of species when it first appears in any trajectory and computing rates from the rules over species counts. Graph matching is then needed only when the simulation encounters an unseen species or reacting pair, and every other event updates species counts. For aggregating systems past the gel point, where almost every event forms a new species, the package complements the rule-level kernel with a *graph store* that keeps molecules and bonds individually, as NFsim does, while retaining the same fixed-point arithmetic and GPU reproducibility.

Section 2 introduces the engine’s six kernels, which combine these elements in different ways. It also describes the four sets of models on which we tested them, the checks that they sample the intended process and throughput, the measure of speed used throughout. Section 3 describes how the elements are implemented for generated networks and compares the engine with other network-based simulators, pSSAlib, bngsim (Hlavacek, 2026) and JumpProcesses (SciML, 2026), on CPUs and GPUs. It closes with seven curated models written in SBML, on which the engine is compared with COPASI (Hoops et al., 2006), libRoadRunner (Welsh et al., 2023) and JumpProcesses. Section 4 describes the rule-level kernel and the graph store, and compares them with the network-free simulators NFsim, KaSim and RuleMonkey across a large collection of models and on aggregating systems through the gel point. The Discussion considers the limits of the engine and the applications it opens, chief among them the stochastic simulation of large mechanistic models of signalling and the sampling of rare events by weighted ensemble. The Methods describe the hardware, software and benchmark protocols.

## 2 The engine and its test sets

The engine advances ensembles of trajectories one reaction event at a time using six kernels, which fall into two groups according to what drives an event (Table 1 and Figure 1).

**Figure 1:**
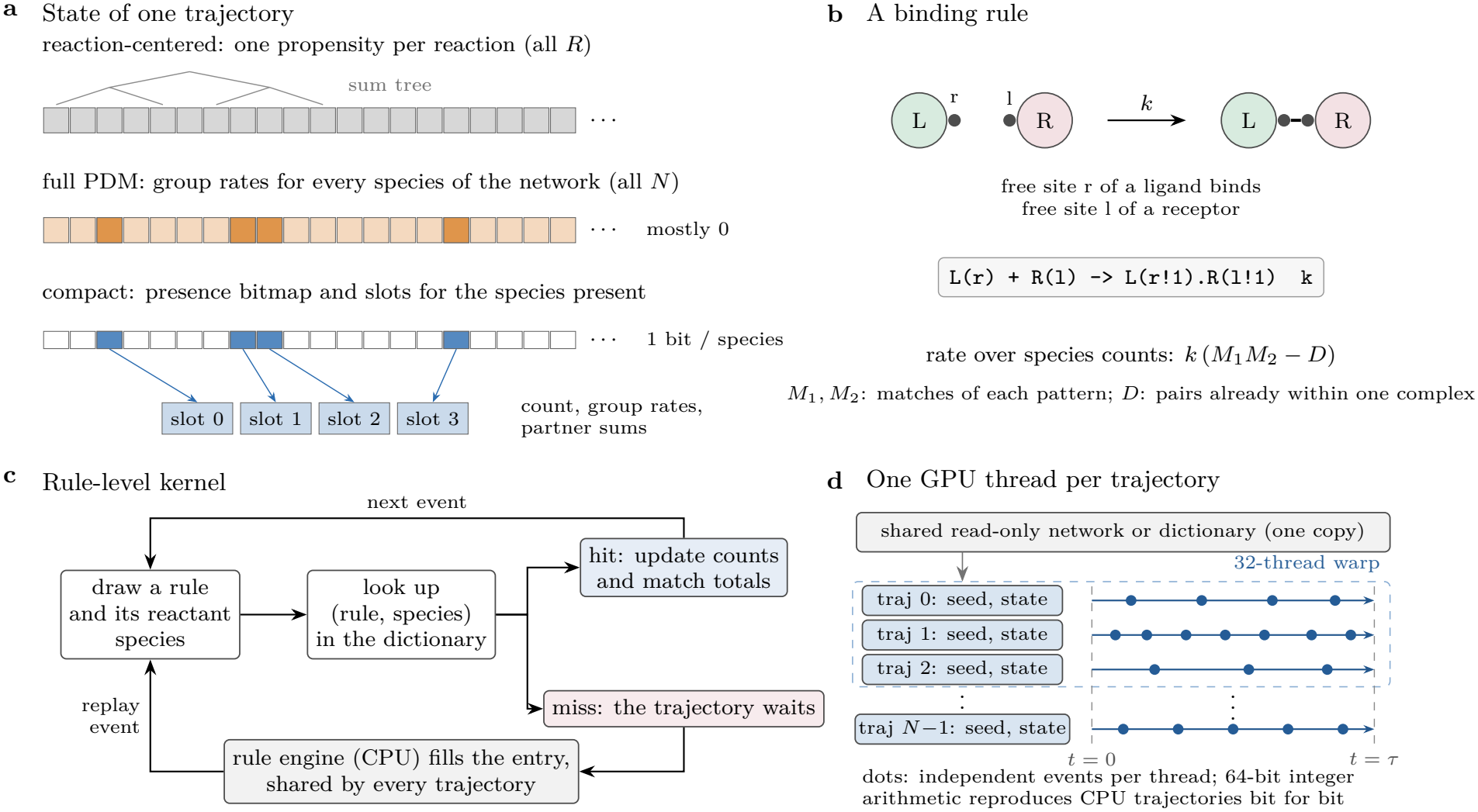
Schematic of the kernels. (a) Per-trajectory state layouts: one propensity per reaction in a sum tree (reaction-centered), group rates for all network species (full PDM), and dense slots for present species indexed by a presence bitmap (compact). (b) The binding rule of Section 4.1 as a graph and in BioNetGen syntax. (c) Rule-level kernel: a drawn rule and reactant pair look up products in the shared dictionary, updating counts on a hit or pausing for the rule engine to fill a miss on the fly before replaying the same draw. (d) One GPU thread per trajectory: threads grouped in 32-thread warps share one read-only network or dictionary and advance independent events from *t* = 0 to *τ* in 64-bit integer arithmetic, reproducing CPU trajectories bit for bit.

**Table 1:** The kernels of ezgillespz. Reaction-level kernels select reactions from a pre-generated BioNetGen or SBML network, whereas rule-level kernels select rules (reading pre-filled or lazily filled tables). All store rates as 64-bit fixed-point integers. PDM, partial-propensity direct method.

| Kernel | Network | State per trajectory | Work per event | Use and scope |
|---|---|---|---|---|
| *Reaction-level* |  |  |  |  |
| Per-model | generated | species counts, in registers | recomputes all propensities | chosen up to 130 reactions (CPU) or 400 (GPU); refused above 1,000 |
| Reaction-centered | generated | one propensity per reaction, in a sum tree | updates affected reactions (sum tree) | bngsim’s algorithm, for comparison; no functional rate laws |
| Full PDM | generated | PDM state for every species of the network | updates changed species and partners | no functional rate laws |
| Compact | generated | PDM state for the species present | same, over present species only | the default; any size; functional rate laws |
| *Rule-level* |  |  |  |  |
| Rule-level | generated in advance, or filled as the simulation runs | counts of the species present; matches of each reactant pattern | updates pattern matches and table lookup (graph ops on misses only) | on the fly: models given as rules; refuses compartments and rules with three or more reactant patterns |
| Graph store | none | molecules and bonds, with the complex of each molecule | local graph update and bidirectional tree search | aggregation; binding, unbinding and state changes on a fixed pool of molecules, without rings |

### 2.1 Kernels

The four *reaction-level* kernels choose the next reaction from a pre-generated network (a BioNetGen .net file or an SBML model), whereas the two *rule-level* kernels choose a rule and then the species or molecules it acts on, computing rates directly from the rules. All kernels are written in Python behind a shared backend abstraction. They compile with Numba (Lam et al., 2015) for CPUs and with numba-cuda for NVIDIA GPUs. A Metal backend runs the same kernels on Apple GPUs using Python-to-Metal Shading Language translation, direct Metal emitters and software double precision where needed (Methods). Because every kernel holds rates as 64-bit fixed-point integers (Section 3.2), both GPU backends reproduce the CPU’s trajectories identically from the same seed. Any model containing a construct that a kernel does not support is refused at load time with the construct named (Table 1).

The four reaction-level kernels differ in the per-trajectory state they store (Table 1, Figure 1a). The *per-model* kernel keeps species counts in registers and recomputes every propensity at each event. The *reaction-centered* kernel keeps one propensity per reaction in a sum tree, as bngsim (Hlavacek, 2026) does. The *full PDM* kernel stores partial-propensity arrays (Ramaswamy et al., 2009) for every species in the network. The *compact* kernel stores that state only for species present in a trajectory (Section 3.1). On generated networks, make_engine defaults to the compact kernel (kind=“compact”) because it handles any network size and functional rate laws. Passing kind=“auto” (also the default in sbml.simulate) selects the per-model kernel (kind=“generated”) up to 130 reactions on the CPU and 400 on the GPU, and the compact kernel above (Section 3.4).

The per-model kernel is refused above 1,000 reactions because its compilation time grows faster than the network.

The two *network-free* kernels require no pre-generated network (Table 1). The *rule-level* kernel tracks present species counts and reactant-pattern match totals (Section 4.1), reading rule products from a table taken either from a generated network or filled on the fly as species and reactant pairs first appear (Section 4.2). The *graph store* instead tracks individual molecules and bonds, as NFsim does, so per-event cost is independent of the number of distinct complexes in aggregating systems (Section 4.5). For rule-based inputs, the modeller selects between these two kernels; automatic switching across reaction- and rule-level kernels occurs only in the package’s weighted-ensemble loop, which can time candidate kernels on an evolved ensemble. On GPUs, each trajectory normally runs on one thread, although the rule-level kernel on the fly can assign a cooperative group of 2 to 32 threads per trajectory to share rate evaluation and species scans, and the graph store assigns an entire 32-thread warp to long connectivity searches.

### 2.2 Test sets

We tested the kernels on four sets of models, each chosen for a different purpose (Table 2). The first consists of eight generated networks spanning 16 to 58,276 reactions (Table 3), used to measure memory and throughput of the reaction-level kernels across network size (Section 3). Two of these, egfr_net and fceri_gamma, are among the five models of Gupta and Mendes (2018), and a third, the B-cell receptor model (24,388 reactions), appears in Section 4.3.

**Table 2:**
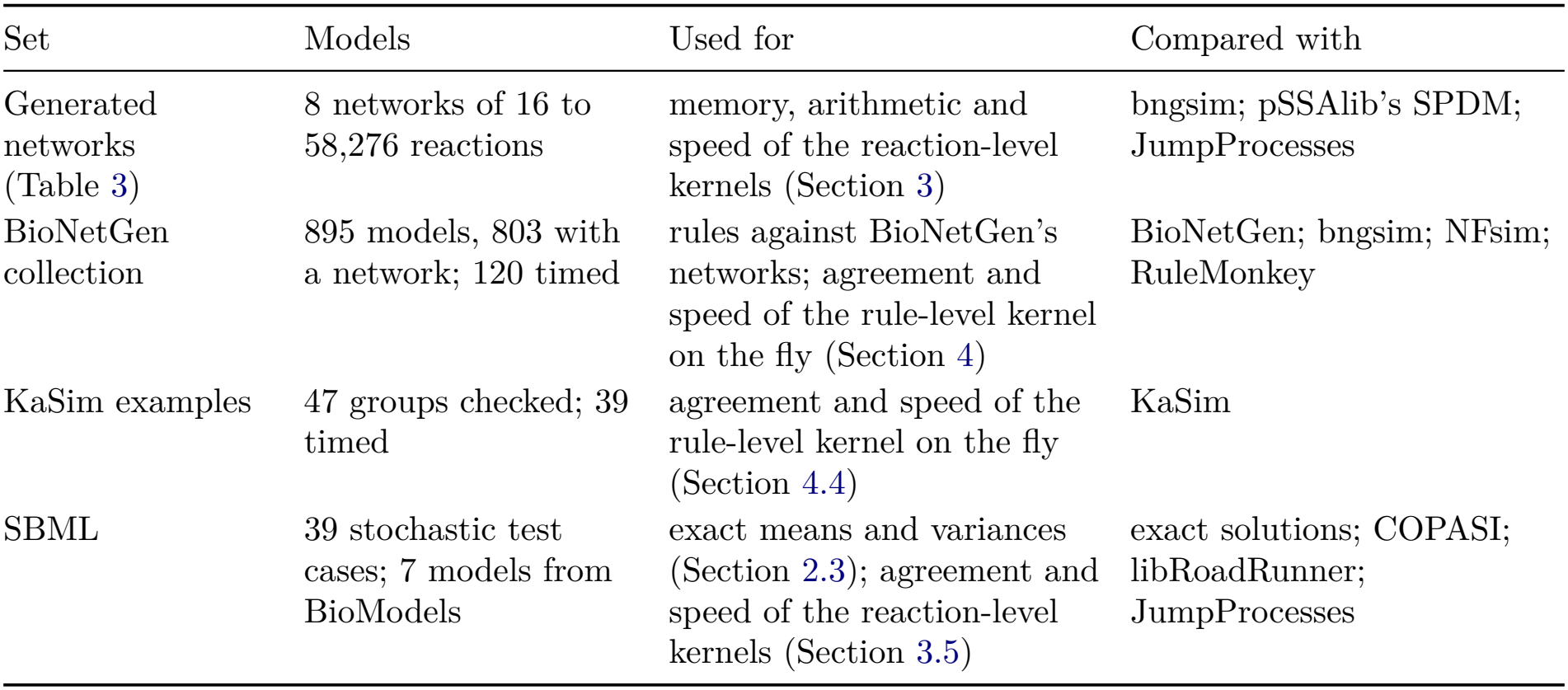
The four sets of models on which the kernels were tested.

**Table 3:**
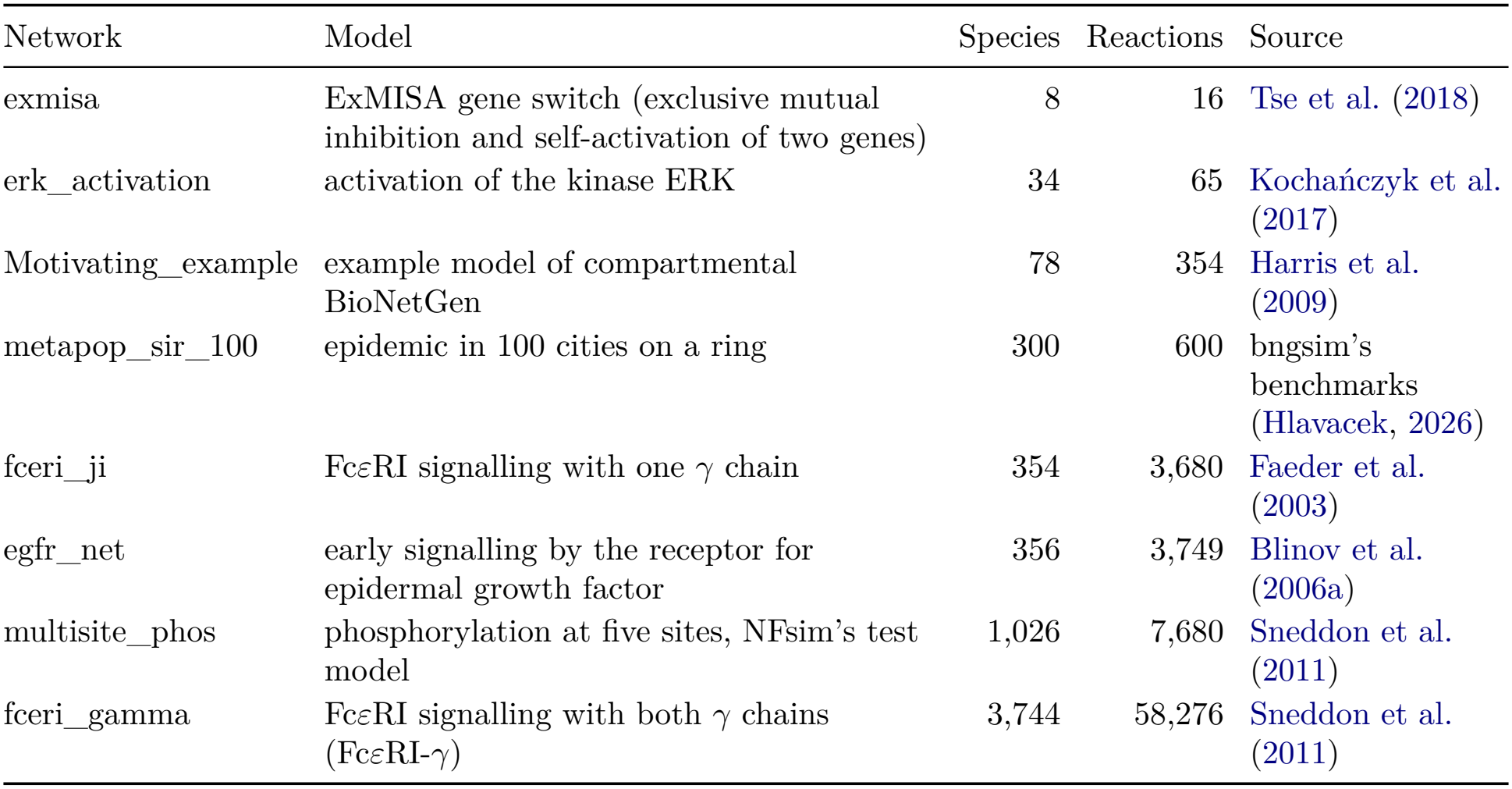
The eight generated networks. The text and tables name each network by its file name.

| Network | Model | Species | Reactions | Source |
|---|---|---|---|---|
| exmisa | ExMISA gene switch (exclusive mutual inhibition and self-activation of two genes) | 8 | 16 | Tse et al. (2018) |
| erk_activation | activation of the kinase ERK | 34 | 65 | Kochańczyk et al. (2017) |
| Motivating_example | example model of compartmental BioNetGen | 78 | 354 | Harris et al. (2009) |
| metapop_sir_100 | epidemic in 100 cities on a ring | 300 | 600 | bngsim’s benchmarks (Hlavacek, 2026) |
| fceri_ji | Fc*ε*RI signalling with one *γ* chain | 354 | 3,680 | Faeder et al. (2003) |
| egfr_net | early signalling by the receptor for epidermal growth factor | 356 | 3,749 | Blinov et al. (2006a) |
| multisite_phos | phosphorylation at five sites, NFsim’s test model | 1,026 | 7,680 | Sneddon et al. (2011) |
| fceri_gamma | Fc*ε*RI signalling with both *γ* chains (Fc*ε*RI-*γ*) | 3,744 | 58,276 | Sneddon et al. (2011) |

The second set, distributed with the package, is a collection of 895 public rule-based models (Methods). BioNetGen generates a network for 803 of them, allowing direct verification of our rule engine against BioNetGen’s reactions; on 120 models selected for highest work per trajectory (100) or species count (20), we benchmarked the rule-level kernel on the fly against NFsim, also reporting the subset from RuleHub’s published-models folder separately since the collection mixes published models with tutorials, fitting variants and test cases (Section 4.4). The third set comprises the example models distributed with KaSim (Boutillier et al., 2018), translated into BioNetGen’s language. The fourth set consists of SBML models from outside rule-based modelling: the 39 stochastic test cases of the SBML Test Suite (Evans et al., 2008), which have exact analytical means and variances, and seven curated BioModels (Malik-Sheriff et al., 2020) of 4 to 1,327 reactions compared against COPASI, libRoadRunner and JumpProcesses (Section 3.5). Models addressing specific questions (the bistable Schlögl model, the ungeneratable T-cell receptor model and aggregating systems) are introduced where used.

### 2.3 Validation

Each kernel was verified in two ways before timing. First, because the arithmetic is integer, GPU runs must reproduce CPU trajectories identically, and every tested case matched. On two NVIDIA GPUs, this covered 32 kernel–network pairs, 11 functional-rate models and 71 on-the-fly rule-level cases. On an Apple M5 Pro GPU, it covered those same 32 pairs and 71 cases, plus 34 graph-store cases across seven aggregating models, 20 thinned reaction-level cases, 27 energy-model cases and 888,278 additional reaction-level trajectories. A three-way harness also compared CPU, NVIDIA RTX 2080 Ti CUDA and Apple M5 Pro Metal across 85 cases spanning all engine families, with zero mismatches (Section 3.2, Supplementary Section S3.1, Methods).

Second, statistical comparisons with reference simulators and exact solutions confirmed that every kernel samples the intended Markov process, using |*z*| *>* 4 as the failure threshold unless stated otherwise (Methods). The compact kernel agreed with bngsim on every network in Table 3 (Supplementary Section S3.2). On BioNetGen’s generated networks, the rule engine reproduced the reactions, symmetry factors and observables of 758 of 803 models while refusing the remaining 45 at load time, 32 for compartments (Supplementary Section S5.4). On the fly, the rule-level kernel agreed with bngsim in 54 comparisons, with NFsim on 76 of 84 models (with BioNetGen’s SSA siding with our engine on the other 8; Supplementary Section S5.5) and with KaSim on all 47 groups of KaSim examples (Supplementary Section S5.6); the graph store agreed with NFsim across all 108 comparisons on aggregating models (Section 4.5). On both CPU and GPU, the engine reproduced the exact means and variances of all 39 stochastic cases of the SBML Test Suite (Evans et al., 2008), giving identical event counts and test statistics across devices from the same seed (Supplementary Section S3.4). The only variance flags occurred at 10 time points in case 00003, a subcritical birth–death process whose heavy-tailed late-time distribution exceeds the suite’s normal-theory range; rescored with the exact fourth cumulant, it passed at every time point.

### 2.4 Throughput

We measure speed as *throughput*, defined as reaction events per wall-clock second summed over an ensemble, and compare simulators by throughput ratio. On CPUs, throughput depends little on ensemble size once all 16 hardware threads are occupied, whereas on GPUs it rises until the device is full (Section 3.4); GPU numbers therefore specify the ensemble size or the peak over tested sizes, and CPU comparators likewise run one process or thread per hardware thread (Methods).

Throughput also varies with trajectory state: at the initial state of Fc*ε*RI-*γ*, a few populated species trigger updates to thousands of reactions, so bngsim ran 0.17 million events per second from the start versus 1.80 million from evolved states (Supplementary Section S4.2). Generated-network benchmarks (Section 3) therefore compare throughput on evolved ensembles (pre-run for 20 segments from the initial state), with initial-state comparisons in Supplementary Section S4.2. Timed across those 20 segments instead, representing a stimulus response, the faster of the full PDM and compact GPU kernels had 13 to 1,180 times the throughput of 16-process bngsim across the eight networks (Methods). Collection (Section 4.4) and SBML (Section 3.5) benchmarks run from the initial state to each model’s end time and report trajectories completed per hour, avoiding dependence on how each tool counts events.

## 3 Efficient simulation of generated reaction networks

For networks generated in advance from BioNetGen or SBML, the compact kernel combines the first two core elements: a partial-propensity state restricted to present species and 64-bit fixed-point arithmetic. Below we evaluate its memory footprint (Section 3.1), numerical accuracy and reproducibility (Section 3.2), CPU and GPU throughput (Sections 3.3–3.4), and performance on curated SBML models (Section 3.5).

### 3.1 Partial propensities stored only for the species present

By restricting the partial-propensity direct method (PDM) state to species present in a trajectory, the compact kernel avoids storing a full-network state per trajectory, so memory scales with present species rather than network size. Consider an event in a trajectory of Fc*ε*RI-*γ*. A reaction-centered simulator such as bngsim (Hlavacek, 2026) stores one propensity per reaction in a sum tree, and after each firing must recompute 1,104.5 reaction propensities on average (up to 4,131) and update the tree. The PDM of Ramaswamy et al. (2009) instead groups propensities by reactant species. For a species *s* with count *x_s_*, let *U_s_* be the sum of rate constants of its unimolecular reactions, *H_s_* that of its *s* + *s* reactions, and *B_s_* the sum, over bimolecular reactant pairs assigned to *s* (Ramaswamy, 2011), of each pair’s rate constant times its partner’s count. The group rate of *s* is then

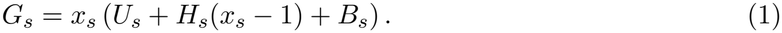

An event draws a species from the group rates, draws a reaction within that group, and updates only the group rates of changed species and any species assigned a pair with them.

In an evolved Fc*ε*RI-*γ* trajectory (after 20 segments of about 5,000 events), however, only about 27 of the 3,744 species are present at once, leaving full PDM arrays nearly empty. The compact kernel therefore keeps a presence bitmap (one bit per species) and a dense slot table holding only present species. Bitwise AND with a fixed partner bitmap locates present partners in work proportional to present species; when a species drops to zero, swap-with-last removal keeps the table dense, as in the n-fold way of Bortz et al. (1975) (Supplementary Section S1.2). Because absent species contribute zero to every group rate, partner sums are rebuilt on species appearance and maintained incrementally thereafter without altering any rate. Post-run rebuild checks after every CPU benchmark confirmed exact state consistency.

Figure 2 compares per-trajectory memory across the eight networks of Table 3. While reaction-centered and full PDM states grow with network size, the compact state grows with present species: on Fc*ε*RI-*γ* it requires 6.9 KB (96 slots of 28 bytes plus 1–2 bytes per network species for the slot map and bitmap), which is 69 times smaller than the reaction-centered state (478.6 KB) and 11 times smaller than full PDM (74.4 KB, about 20 bytes per species). Slot capacity is set before a run from double the maximum species present across the ensemble, plus one 16-slot block, rounded to whole blocks (Supplementary Section S1.2). Memory savings depend on occupancy: trajectories held 58–82% of network species on the three networks of 65–600 reactions (where spare slots made the compact state comparable to or slightly larger than full PDM), versus 0.7–14% on the four networks of 3,680 reactions or more, where compact was smallest and reached a 69-fold reduction over reaction-centered on Fc*ε*RI-*γ*. The two compact points near 3,700 reactions reflect different occupancies on similarly sized networks (fceri_ji, 18 species present; egfr_net, 50).

**Figure 2:**
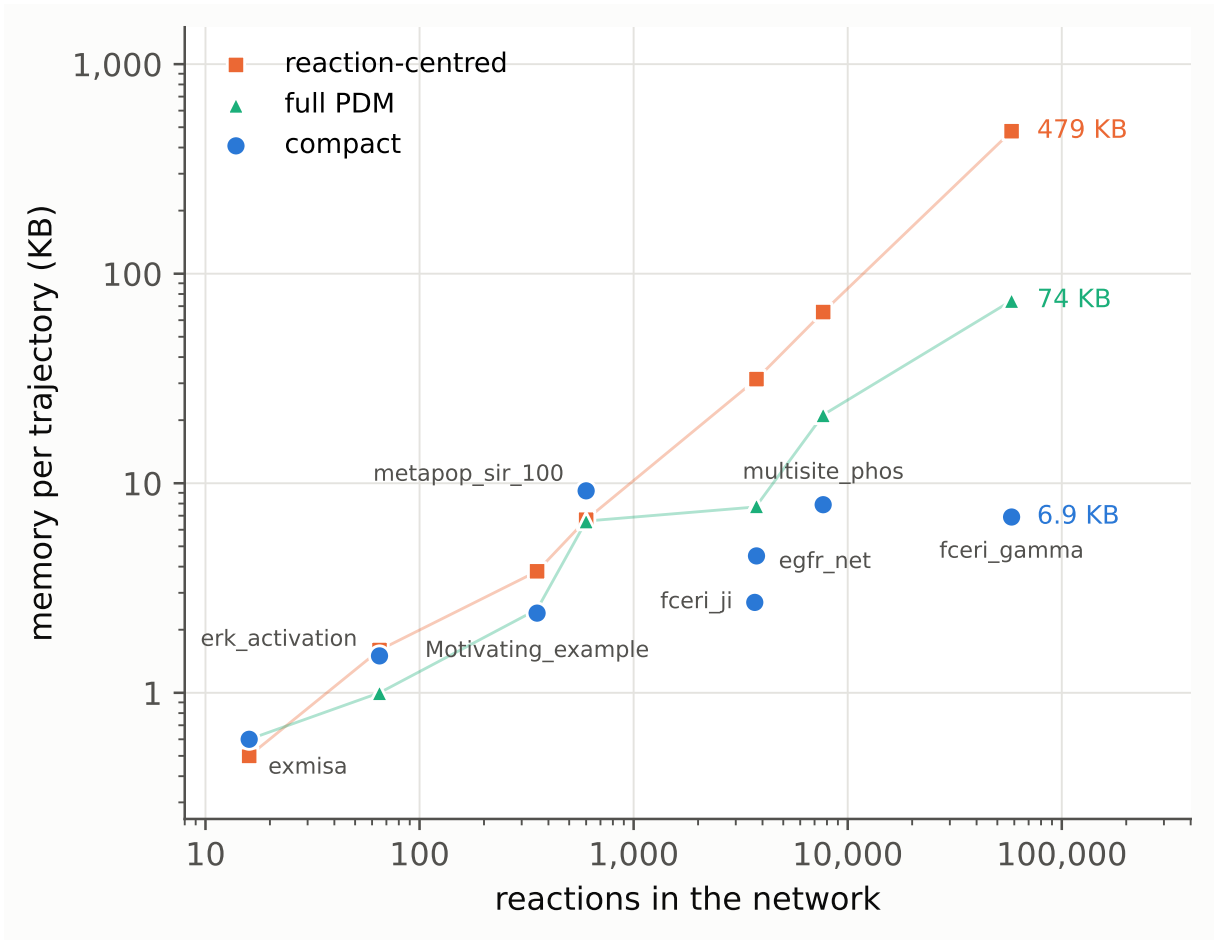
Memory per trajectory versus reaction count across Table 3’s eight networks. Shown for reaction-centered (sum tree), full PDM (all species) and compact (present species only) layouts, computed from kernel array sizes on an NVIDIA RTX 5070 Ti. The two compact points near 3,700 reactions are fceri_ji (3,680) and egfr_net (3,749).

Because a GPU holds every active trajectory in device memory, smaller per-trajectory state directly raises concurrency. On Fc*ε*RI-*γ*, 14.7 GB free on a 16 GB GPU fits about 32,000 reaction-centered or 200,000 full PDM trajectories, compared with 2.2 million compact trajectories; even 6.9 GB free on an 8 GB GPU fits about 1 million, and both GPUs ran 256,000 compact trajectories as a single ensemble.

### 3.2 Reaction choice in fixed-point integer arithmetic

Choosing reactions in 64-bit fixed-point arithmetic provides accuracy, speed and cross-device reproducibility together, at the cost of a small rounding of rate constants (Table 4). Every propensity is stored as a 64-bit integer multiple of a model-specific unit 2*^−b^* chosen so the total propensity tot fits in 64 bits (Supplementary Section S2.1). Given a uniform 64-bit integer *u*, a multiply-shift draw (Overton, 2011; Lemire, 2019) computes *r* = ⌊*u* tot*/*2^64^⌋ ∈ [0, tot) and selects the first reaction whose cumulative propensity exceeds *r*. This selects each reaction within 2*^−^*^63^ of its exact probability (versus about 2*^−^*^53^ in double precision), never selects a zero-propensity reaction (Supplementary Section S2.2) and keeps incremental group-rate and partner sums free of rounding drift over millions of events. On a consumer GPU, where double precision is slow, fixed point ran 16 times faster than double precision while guaranteeing identical trajectories across CPU and GPU from the same seed.

**Table 4:** Reaction-choice precision and speed across three arithmetics, ExMISA gene switch. Resolution (as a fraction of total propensity) and rounding bounds are properties of each arithmetic, except fixed-point rate-constant rounding, which shows the maximum across Table 3’s eight networks and five additional models (Section 3.2). Firing error (largest relative difference from double precision) and throughput were measured on 1,000,000 ExMISA trajectories with identical random numbers on an NVIDIA RTX 5070 Ti using three hand-written ExMISA kernels differing only in arithmetic.

|  | 64-bit fixed point | double precision | single precision |
|---|---|---|---|
| Resolution of the reaction choice | 2<sup>−63</sup> | 2<sup>−53</sup> | 2<sup>−24</sup> |
| Rounding of a rate constant | 5.8 × 10<sup>−6</sup> | 10<sup>−16</sup> | 6 × 10<sup>−8</sup> |
| with thinning | 10<sup>−19</sup> |  |  |
| Rounding of a waiting time | 6 × 10<sup>−8</sup> | 10<sup>−16</sup> | 6 × 10<sup>−8</sup> |
| Largest error in firings | 1.8 × 10<sup>−6</sup> | 0 | 0.255 |
| Billion events per second | 47.53 | 2.98 | 33.71 |

Because every rate constant is rounded to the common unit 2*^−b^* set by the model’s peak total propensity, constants many orders of magnitude below that total lose relative precision. Across the eight networks of Table 3 and five additional models at engine-chosen scales, the largest relative rounding was 5.8 × 10*^−^*^6^, occurring on erk_activation (where bimolecular constants reach 6 × 10*^−^*^10^ s*^−^*^1^ molecule*^−^*^1^ alongside 3 million molecules); no constant on the other seven networks rounded by more than 7.3 × 10*^−^*^9^. A higher total propensity forces a coarser scale, raising erk_activation’s maximum rounding to 4.4 × 10*^−^*^4^ at scale 2^40^ versus 2^46^. Waiting times are likewise drawn with integer arithmetic: the top 24 bits of a 64-bit random integer yield an exponential variate with 2^24^ equiprobable values, capped at 25 ln 2 ≈ 17.3 mean waiting times (an event of probability 3.0 × 10*^−^*^8^), followed by a single-precision division by tot that adds at most 6 × 10*^−^*^8^ relative rounding (Supplementary Section S2).

Single precision, though fast on consumer GPUs, resolves only about 2*^−^*^24^ of the total propensity and therefore distorts rare reactions. In the ExMISA gene switch (8 species, 16 reactions), gene-state transitions have rate constants around 10*^−^*^5^ and propensity shares near 10*^−^*^7^. Running the same 1,000,000 trajectories (5.2 billion events) through the three kernels of Table 4, the slowest reaction fired 757 times in single precision versus 603 times in both double precision and fixed point (Figure 3). Although mean species counts agreed within 2 standard errors, single precision increased the state-switching rate by 12% (95% confidence interval 11–14%), whereas fixed point matched double precision to within 1.8 × 10*^−^*^6^ on every reaction (Supplementary Section S2.6) while running fastest of the three (47.53 billion events per second versus 33.71 in single precision and 2.98 in double precision).

**Figure 3:**
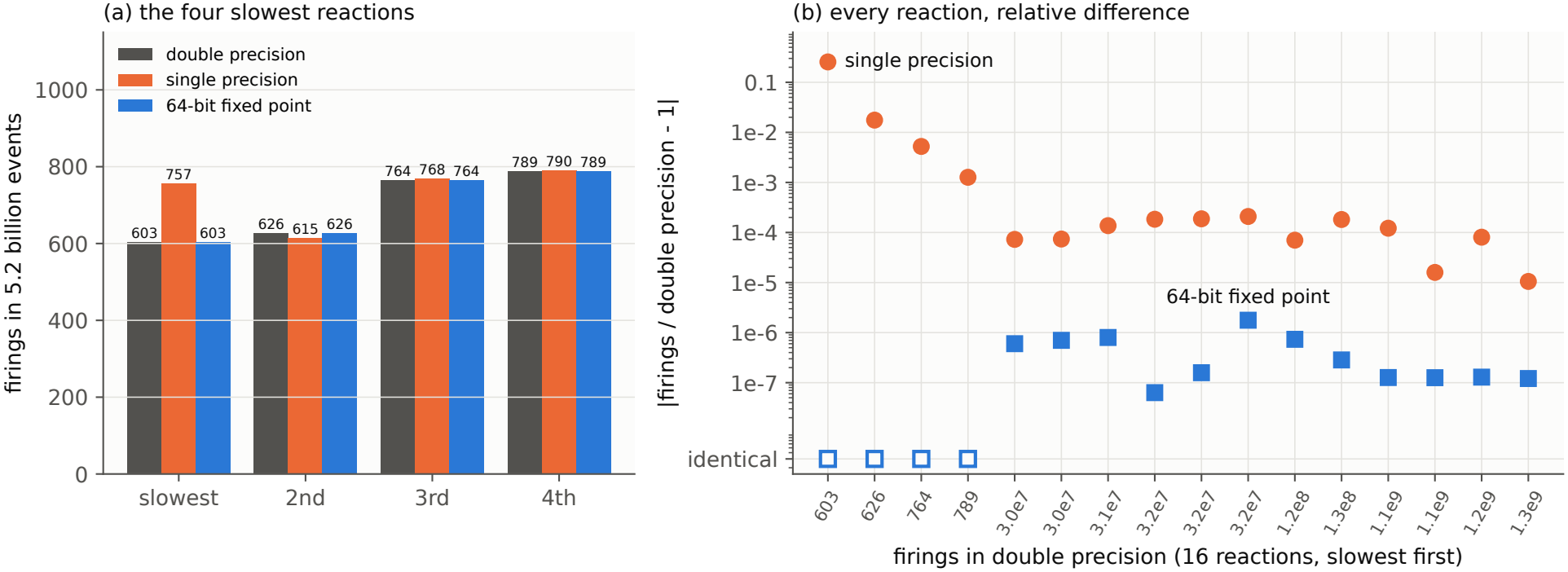
Reaction-firing error by arithmetic, ExMISA gene switch. (a) Total firings of the four slowest reactions over 1,000,000 trajectories (5.2 billion events). (b) Relative firing-count difference from double precision across all reactions versus double-precision firing count (hollow markers: exact match). NVIDIA RTX 5070 Ti, identical random numbers across kernels.

The thin option reduces rate-constant rounding via Poisson thinning (Lewis and Shedler, 1979), as in rejection-based SSAs (Slepoy et al., 2008; Yang et al., 2008; Thanh et al., 2014). Any constant rounded by more than 10*^−^*^6^ is rounded up and accepted upon firing with probability equal to the ratio of its true and rounded values, rejecting excess firings as null events. This holds every constant within about 10*^−^*^19^ while preserving CPU–GPU identity. Among the networks of Table 3, only erk_activation triggers thinning, retaining 0.88–0.98 of unthinned GPU throughput across kernels and 0.97–1.00 on the CPU (Supplementary Section S2.4).

Because reaction selection and waiting-time draws are integer, the clock’s few floating-point steps are single IEEE operations (Supplementary Section S2.7) and each trajectory owns an independent counter-based random stream (Supplementary Section S2.8), GPU kernels reproduce CPU trajectories bit for bit from the same seed, making any discrepancy a bug in the GPU port. Keeping propensities and reaction choice in 64-bit integers also enables native execution on Apple Silicon GPUs via Metal Shading Language, which lacks a hardware double-precision type altogether; on Metal, even the intra-segment clock is represented as a 64-bit fixed-point integer (Supplementary Section S3.1), allowing all six kernels to run natively without double-precision hardware. SHA-256 hashes of final counts and event totals matched identically across CPU, NVIDIA CUDA and Apple Metal in every tested case, including 85 three-way cross-platform comparisons spanning all engine families (Section 2.3, Table S2, Supplementary Section S3.1).

### 3.3 Throughput on the CPU

Even on the CPU alone, the compact kernel’s throughput stayed nearly flat across network sizes while competing simulators slowed sharply (Figure 4). Across the seven networks of 65 to 58,276 reactions compared against all three tools, 16-thread compact throughput varied by a factor of only 2.1, compared with 47 for 16-process pSSAlib SPDM and 234 for 16-process bngsim. Whereas compact-kernel work scales with present species, SPDM loops over all species groups at each step and bngsim updates every reaction affected by an event. All throughputs in this section are best-of-three timings on evolved ensembles with start-up and compilation untimed (Section 2.4, Methods). Among our own kernels on Fc*ε*RI-*γ* (256 trajectories), species grouping raised throughput 3.8-fold (full PDM 59.46 versus reaction-centered 15.75 million events per second) because each firing alters few species counts but many reaction propensities, and storing only present species added a further 2.1-fold gain (compact 125.54 million events per second) by keeping a few dozen active slots in cache. Compact was our fastest CPU kernel on every network except erk_activation, where the reaction-centered kernel was slightly faster (188.93 versus 179.61 million events per second; Table S3).

**Figure 4:**
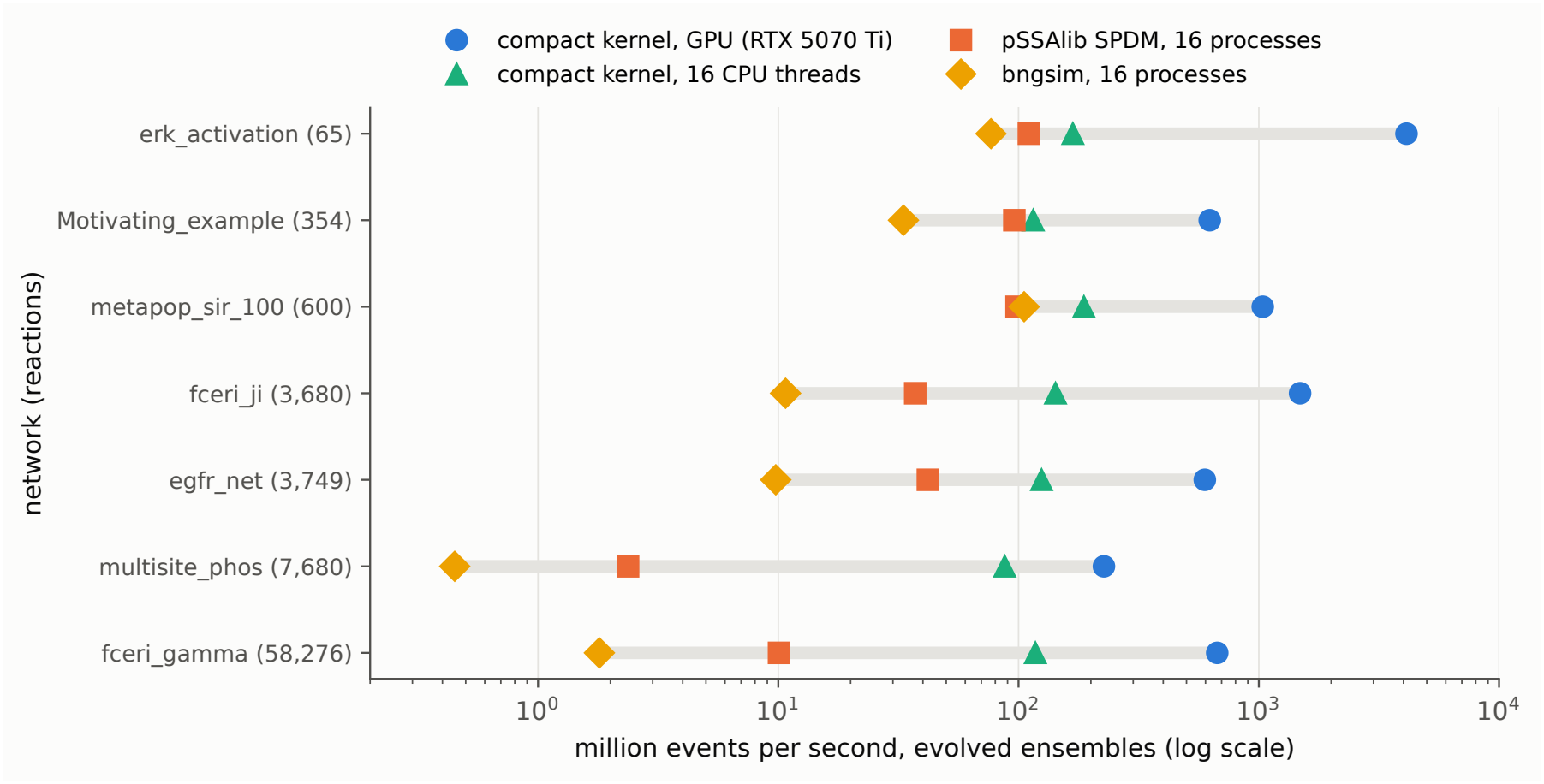
CPU and GPU throughput versus network size on generated networks. Million events per second on evolved ensembles across seven networks of Table 3 (ordered by reaction count) for the compact kernel on 16 CPU threads and GPU, and 16-process pSSAlib SPDM and bngsim. AMD Ryzen 7 9700X and NVIDIA RTX 5070 Ti.

Against pSSAlib’s SPDM (Ostrenko et al., 2017), which Gupta and Mendes (2018) found fastest among 13 CPU simulators at large molecule counts and long times, the compact kernel achieved 1.1–28.3 times higher throughput on one thread and 1.2–36.9 times on 16 threads after confirming statistical equivalence (Supplementary Section S4.1, Methods). The advantage peaked on the two largest networks, reaching 28.3 and 36.9 times on multisite_phos and 22.5 and 11.7 times on fceri_gamma (where 85% of each 16-process SPDM run went to set-up, making the set-up-subtracted 16-process estimate noisy; with per-realization set-up included, the 16-thread ratio is 32.1; Supplementary Section S4.1). The exmisa network was omitted because pSSAlib does not support trimolecular reactions.

Against the fastest 16-thread CPU method of Julia’s JumpProcesses (SciML, 2026) on each network, the compact kernel had 0.9–87 times the throughput (Supplementary Section S4.6): JumpProcesses matched or slightly outpaced it on erk_activation and metapop_sir_100, but fell behind by factors of 72 on multisite_phos and 87 on fceri_gamma.

### 3.4 Throughput on the GPU

The compact state’s algorithmic gains multiply on the GPU by fitting far more concurrent trajectories in device memory. Using the faster of the full PDM and compact kernels at its peak ensemble size, the GPU added a factor of 3.4–21.8 over the fastest CPU simulator (ours or bngsim) on the same machine (Figure 4, Table S5). Across Figure 4’s seven networks, GPU throughput varied by a factor of 18.2 for the compact kernel and 10.3 for the faster of the two kernels (versus 2.1 on 16 CPU threads), so the GPU gain was largest on smaller networks.

A GPU outruns the CPU only when the ensemble is large enough to saturate its threads, since each kernel launch lasts as long as its busiest trajectory and single-trajectory latency is higher than on a CPU (Figure 5, Supplementary Section S4.3). On the Schlögl model (Schlögl, 1972) with launch overhead included, the GPU crossed 16 CPU threads at 768 trajectories (1.07 times CPU), reached 38 times at 32,000 trajectories and peaked at 44.23 billion events per second (88 times CPU) at 1,024,000 trajectories. Beyond the peak, throughput settled to 14.9–32.7 billion events per second across 8–525 launches per segment up to 262,144,000 trajectories; the next doubling (about 512 million) would have fitted in GPU memory but exceeded the 32 GB of free host memory (requiring about 46 GB).

**Figure 5:**
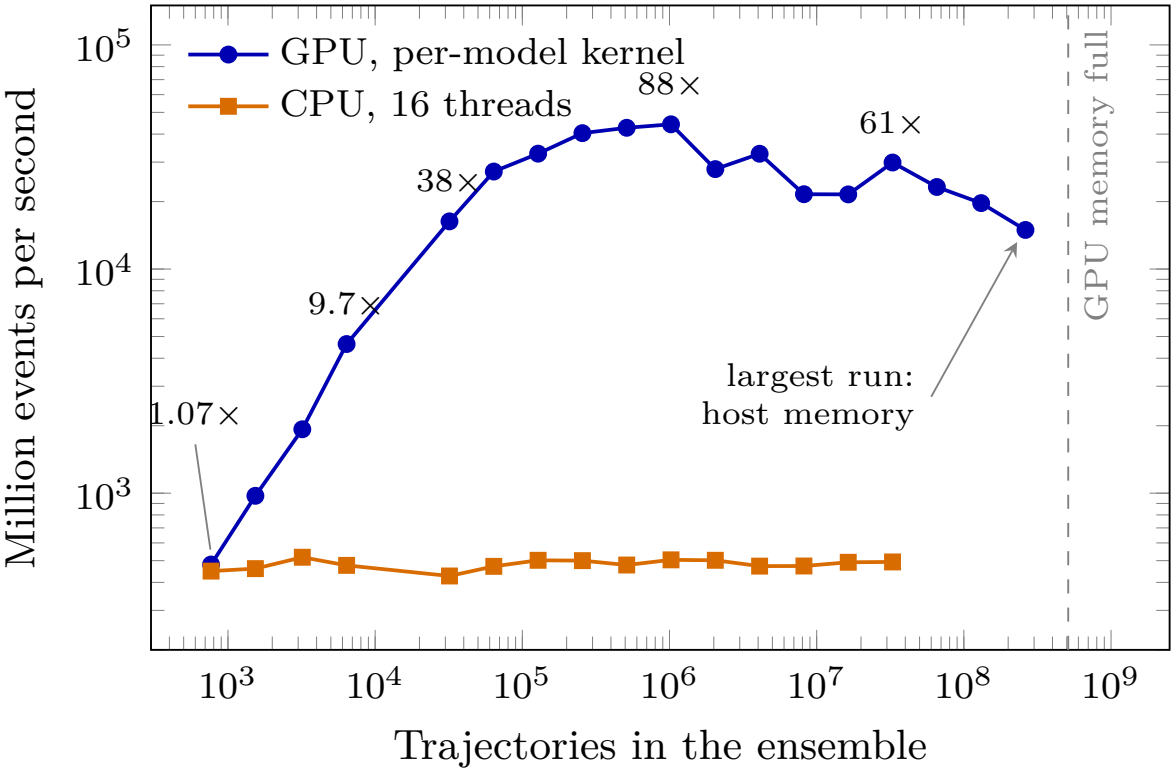
Throughput versus ensemble size, Schlögl model. Million events per second (launch overhead included) for the per-model kernel on GPU and 16 CPU threads (timed up to 32,768,000 trajectories), with trajectories distributed evenly across model states. Labels show GPU-to-CPU ratios; the dashed line marks the GPU memory ceiling, while host memory limited the largest ensemble run. AMD Ryzen 7 9700X and NVIDIA RTX 5070 Ti.

On small networks (up to 400 reactions under automatic GPU selection; Section 2.1), the per-model kernel achieves the highest GPU throughput by holding species counts in registers and hard-coding propensity expressions. On ExMISA (1,000,000 trajectories), it reached 33.03 billion events per second, 7.1 times the fastest general kernel (reaction-centered, 4.67 billion). That is below the 47.53 billion of Table 4’s hand-written ExMISA kernel, which sorted trajectories and used a single-precision clock. Across the benchmark networks, the per-model kernel beat all general kernels up to 354 reactions, but by 600 reactions recomputing every propensity per event made it 2.8 times slower than compact.

Assigning one GPU thread per trajectory outperformed sharing a 32-thread warp per trajectory on the compact kernel, despite branch divergence and scattered slot reads. On Fc*ε*RI-*γ*, firing updates took about 72% of event time, and running all 32 trajectories in a warp took 4.68 times as long per step as running one, yielding a 6.8-fold net speedup over serial execution. A warp-per-trajectory kernel (Komarov and D’Souza, 2012) would therefore need at least a 6.8-fold intra-event speedup to break even; a bit-exact cooperative compact kernel using 2 to 32 threads per trajectory achieved only 0.10–0.34 times single-thread throughput with a full warp and at most 1.07 times at any group size (Supplementary Section S4.4). Memory bandwidth stayed at 7.8% of peak, indicating latency-bound scattered accesses rather than bandwidth saturation (Supplementary Section S4.4). Existing general-purpose GPU simulators could not match these throughputs or load the larger networks. JumpProcesses’ GPU kernel (SciML, 2026) beat our 16 CPU threads only on the two smallest networks and trailed our GPU kernel on all of them (Supplementary Section S4.6). PySB’s GPU_SSA (Pino et al., 2020; Lopez et al., 2013) stages the dense stoichiometry matrix in 49,152 bytes of on-chip shared memory per thread block, limiting models to about 12,000 species-by-reaction entries (roughly 110 species and 110 reactions); the compiler therefore rejected egfr_net (5,338,576 bytes) and fceri_ji, and its per-thread full propensity array would still restrict concurrency on large networks even in global memory. Among other GPU simulators, code was unavailable for Li and Petzold (2010), Komarov and D’Souza (2012) and a warp-per-trajectory solver planned for Lattice Microbes v3.0 (Parvez and Luthey-Schulten, 2026), and we have not yet benchmarked Köster et al. (2022) or the JAX-based libraries stochastix (Mottes et al., 2026) and crn-jax (Henry, 2026).

Because 64-bit fixed-point arithmetic needs no hardware double precision, all six kernels also run natively on Apple Silicon GPUs via Metal (Supplementary Section S4.5). On an Apple M5 Pro (16 GPU cores, 15 CPU cores), the reaction-level kernels reached 532 million to 10.40 billion events per second from initial states across eight models up to Fc*ε*RI-*γ*, running 2.3–5.0 times faster than the fastest CPU kernel on the chip (2.3–6.9 times faster than the same kernel on 15 CPU threads; Table S8). On evolved ensembles of the two largest networks, the compact kernel reached 408 million events per second on Fc*ε*RI-*γ* and 341 million on multisite_phos (1.84 and 2.03 times the chip’s CPU; Supplementary Section S4.5). Reworking the compact kernel for Metal also sped up every other backend, yielding geometric-mean gains of 1.73-fold on Apple Metal, 1.16–1.23-fold on NVIDIA CUDA GPUs and 1.13–1.17-fold on CPUs while preserving bit-exact identity across all platforms (Table S7, Supplementary Section S4.5). Exact GPU stochastic simulation therefore runs on unified-memory laptops as well as discrete CUDA workstations.

### 3.5 Throughput on curated SBML models

To test standard Systems Biology Markup Language (SBML) workflows alongside BioNetGen models, we benchmarked ezgillespz on seven curated models from BioModels (Malik-Sheriff et al., 2020), spanning 4 to 1,327 reactions from a genetic toggle switch (Gardner et al., 2000) to an ErbB signalling cascade (Chen et al., 2009) (Table 5). Four of these models were originally formulated as deterministic whole-cell ODEs; we scaled their volumes or copy numbers down to keep the slower CPU comparators affordable while benchmarking realistic signalling topologies and kinetic laws (Methods, Supplementary Section S4.7). Each model was converted to discrete molecule counts and propensities and checked against COPASI (Hoops et al., 2006), libRoadRunner (Welsh et al., 2023) and Julia’s JumpProcesses (SciML, 2026) (imported via SBMLImporter.jl and Catalyst (Loman et al., 2023)) across all observable means before timing; every comparator passed (largest |*z*| = 3.31 against a threshold of 4; Methods, Supplementary Section S4.7).

**Table 5:** The seven curated SBML models from BioModels. Entry gives the BioModels ID (e.g., 507 = BIOMD0000000507); species and reaction counts reflect split reversible reactions (Methods). Scaling gives the molecule-count conversion (dimensionless counts, compartment volume for nM inputs, as written, or 1/1,000 of cellular counts; Supplementary Section S4.7). MAPK, mitogen-activated protein kinase; EGF, epidermal growth factor.

| Entry | Model | Species | Reactions | Scaling | Source |
|---|---|---|---|---|---|
| 507 | Toggle switch | 3 | 4 | read as counts | Gardner et al. (2000) |
| 10 | MAPK oscillator | 8 | 10 | 0.1 pL | Kholodenko (2000) |
| 12 | Repressilator | 6 | 12 | as written | Elowitz and Leibler (2000) |
| 35 | Circadian oscillator | 9 | 16 | as written | Vilar et al. (2002) |
| 28 | MAPK switch | 16 | 27 | 0.01 pL | Markevich et al. (2004) |
| 19 | EGF receptor to MAPK | 93 | 216 | 1/1,000 | Schoeberl et al. (2002) |
| 255 | ErbB signalling | 500 | 1,327 | 1/1,000 | Chen et al. (2009) |

Figure 6 compares whole-machine throughput across all seven models (exact rates in Table S10). On 16 CPU threads, ezgillespz reached 131.3–604.5 million events per second, beating 16-process COPASI by 2.5–45 times and libRoadRunner by 21–178 times on every model. Against 16-thread JumpProcesses, our CPU engine completed 2.6–7.5 times as many trajectories per hour on six models and matched it on the 216-reaction EGFR cascade of Schoeberl et al. (2002). As on the BioNetGen networks, the gap widened sharply at large network size: moving from Schoeberl’s 216-reaction model to Chen’s 1,327-reaction model left ezgillespz’s CPU throughput nearly unchanged (134.0 to 131.3 million events per second), whereas JumpProcesses slowed 4.1-fold, libRoadRunner 5.0-fold and COPASI 16-fold. On the GPU, ezgillespz added a further 4.0–71-fold speedup over our 16-thread CPU, reaching 626.6 million to 29.51 billion events per second and 11.5–189 times JumpProcesses’ throughput (excluding the 4-reaction toggle switch, whose 65,536 GPU trajectories finished in 0.02 s, too fast to time reliably).

**Figure 6:**
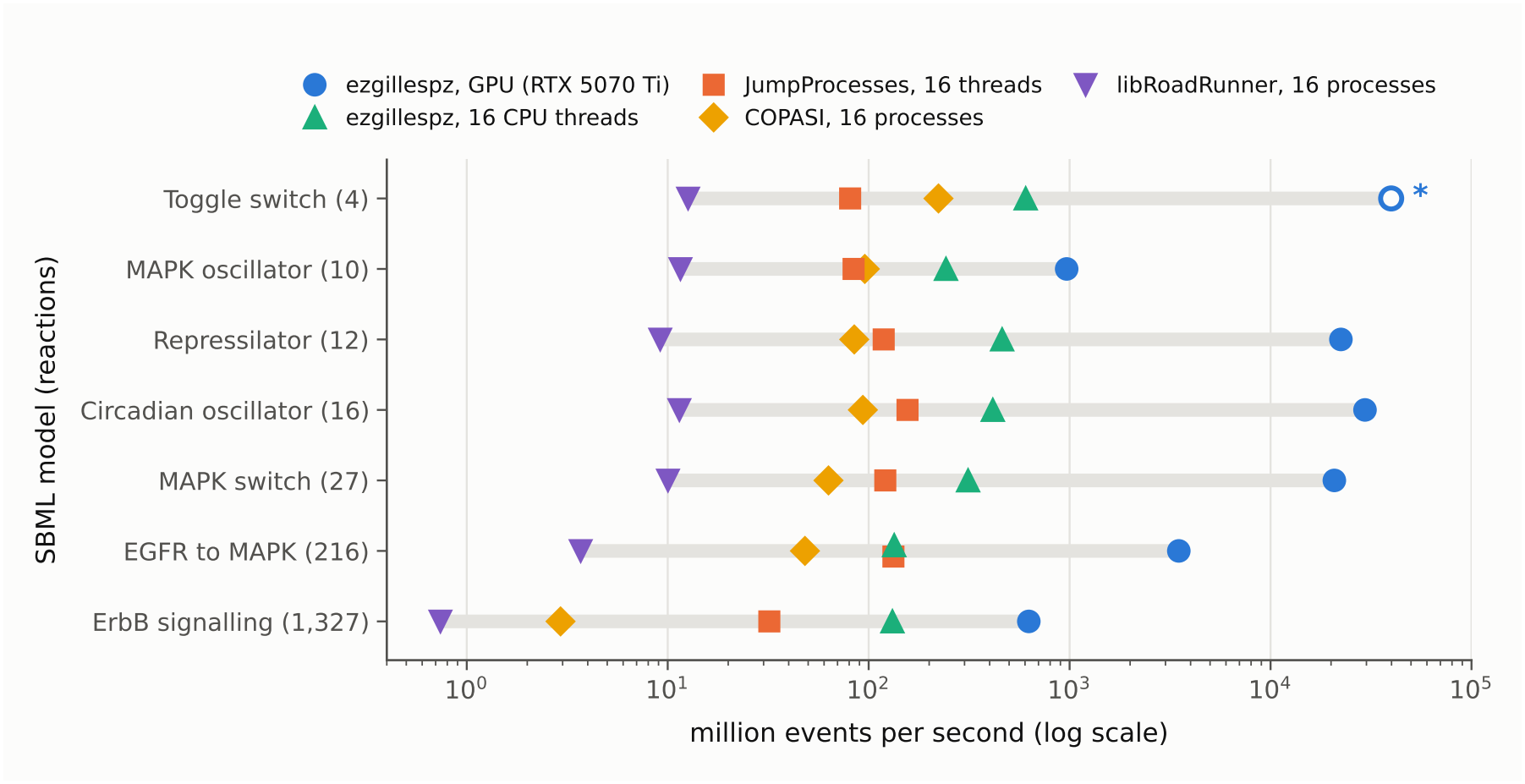
CPU and GPU throughput on the seven curated SBML models. Million events per second across Table 5’s models (ordered by reaction count) for ezgillespz (faster of per-model and compact kernels on 16 CPU threads and GPU), 16-thread CPU JumpProcesses, and 16-process COPASI and libRoadRunner (fixed per-trajectory overhead removed; exact rates in Table S10). The hollow circle with an asterisk marks the 4-reaction toggle switch, whose 65,536 GPU trajectories finished in 0.02 s, too fast for reliable timing. AMD Ryzen 7 9700X and NVIDIA RTX 5070 Ti.

Automatic size-based kernel selection (kind=“auto”, Section 2.1) chose the faster of the per-model and compact kernels on every model and device. On the CPU, the per-model kernel ran 2.0–6.3 times faster than compact on the five small models up to 27 reactions, whereas compact was 2.8 times faster on Schoeberl’s 216-reaction model. On the GPU, per-model stayed faster through 216 reactions, while Chen’s 1,327-reaction model (above the 1,000-reaction compilation limit) used compact alone.

## 4 Simulation without a generated network

When a rule-based model’s network is too large to generate, ezgillespz offers two network-free kernels embodying the two standard state representations (Table 1). The graph store, like NFsim (Sneddon et al., 2011) and KaSim (Boutillier et al., 2018), tracks every molecule and bond explicitly, paying for graph operations at every event and memory per molecule. The rule-level kernel on the fly instead represents every species by its population count, as hybrid particle/population simulation (Hogg et al., 2014) does for modeller-selected species, invoking graph operations only when the ensemble first meets a species or reacting pair. Which representation wins thus depends on how often unseen species appear, a question first raised by Moleculizer’s on-the-fly generation (Lok and Brent, 2005) and debated soon after (Blinov et al., 2005). Below we describe rule-level rate evaluation (Section 4.1) and lazy dictionary filling (Section 4.2), benchmark rule-level throughput against reaction-level kernels and NFsim on scaled generated networks (Section 4.3), compare on-the-fly throughput against NFsim, KaSim and RuleMonkey where unseen species are rare (Section 4.4), and turn to aggregating systems with the graph store (Section 4.5).

### 4.1 Rates computed from the rules

In BioNetGen (Faeder et al., 2009) and the *κ*-calculus (Danos and Laneve, 2004), molecules carry components with optional internal states and bonds, species are connected molecular graphs (complexes), and each reactant pattern of a rule specifies only the sites governing an interaction, matching a species once per graph embedding; the components modified by the rule form its reaction center. Consider a rule binding a free ligand site to a free receptor site with rate constant *k* (Figure 1b). Letting *M*_1_ and *M*_2_ be the count-weighted match totals of the two reactant patterns summed over present species, and *D* the number of matched site pairs lying within the same complex (excluded for bimolecular inter-complex binding), the propensity of a one- or two-pattern rule *r* with reaction-center symmetry factor *g_r_* is

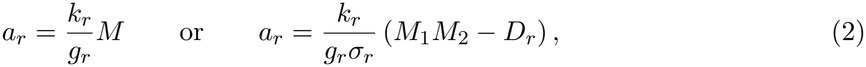

where *σ_r_*= 2 for identical reactant patterns and *σ_r_*= 1 otherwise (Supplementary Section S5.1). This is the rejection-free rule-level rate law of Yang and Hlavacek (2011) (implemented in RuleMonkey (Colvin et al., 2010)), evaluated over species populations rather than individual molecules.

Each trajectory stores a compact slot table of present species (Section 3.1) and the match total of each reactant pattern, updating only patterns matching species whose counts changed. An event draws a rule in 64-bit fixed point (Section 3.2), draws its reacting species and site from the match counts, and reads the products from a table keyed by rule and reactant species. Whenever the common fixed-point scale would round a rule’s rate constant by more than 10*^−^*^6^, that rule keeps its constant to 40 significant binary digits at its own scale, multiplies by the match total in 128-bit arithmetic and rounds the resulting rate once to the common scale, holding every constant within 10*^−^*^6^ (Supplementary Section S5.2).

### 4.2 On-the-fly discovery of species and reactions

On the fly, the rule-level kernel populates both required tables lazily from the seed species. A *species dictionary* indexes seen complexes by canonical graph label (Blinov et al., 2006b), computing each new species’ reactant-pattern match counts once upon arrival. A *reaction dictionary* maps each combination of rule and reactant species to its product reactions, weighted by reaction-center placements, filling each entry the first time any trajectory draws that combination. Pattern matching, rule application and canonical labelling are performed by rbe, a Rust rule engine bundled with ezgillespz. Every subsequent event on cached species and reactant combinations reduces to table lookup and count updates (Supplementary Section S5.1).

Earlier on-the-fly generators expanded every possible reaction of each newly populated species (Faulon and Sault, 2001; Lok and Brent, 2005; Faeder et al., 2009), spending memory and time on reactions that rarely fire and making per-event cost grow with the discovered network. The rule-level kernel differs in three ways: it fills entries only for combinations of rule and reactant species that actually fire, evaluates rates at the rule level so per-event work does not grow with the discovered network, and shares a single dictionary across the entire ensemble. Sharing one dictionary means that once any trajectory discovers a new species or reacting pair, its match counts and product entry are cached once and reused immediately by every other trajectory, amortizing graph-matching work across thousands of concurrent trajectories rather than repeating it per trajectory as molecule-based simulators do. On GPUs, the dictionaries are maintained in CPU (host) memory by the Rust rule engine rbe and copied to GPU memory as read-only lookup tables between launches. When a GPU trajectory draws a missing entry, it halts before the event; after the launch ends, the CPU fills all missing keys in deterministic order and updates the GPU tables, and halted trajectories replay the exact same draw on the next launch, preventing selection bias while a matched fill schedule preserves bit-exact CPU–GPU identity. Rule applications rejected by BioNetGen’s semantics execute as null reactions that leave counts unchanged (Supplementary Section S5.1).

### 4.3 Throughput on scaled generated networks

On models whose networks BioNetGen can generate, match counts and product tables can be pre-filled from the network, isolating the cost of evaluating rates per rule (typically far fewer than reactions, e.g., 22 rules versus 58,276 reactions in Fc*ε*RI-*γ*). Figure 7 compares our compact and rule-level kernels with bngsim and NFsim across the three largest models of Gupta and Mendes (2018), scaled in molecule counts by up to 100-fold while holding all rate constants fixed, as in Gupta and Mendes (2018). These configurations serve as illustrative scaling points rather than a systematic sweep, and holding rate constants fixed accelerates bimolecular reactions relative to unimolecular ones without changing the underlying network.

**Figure 7:**
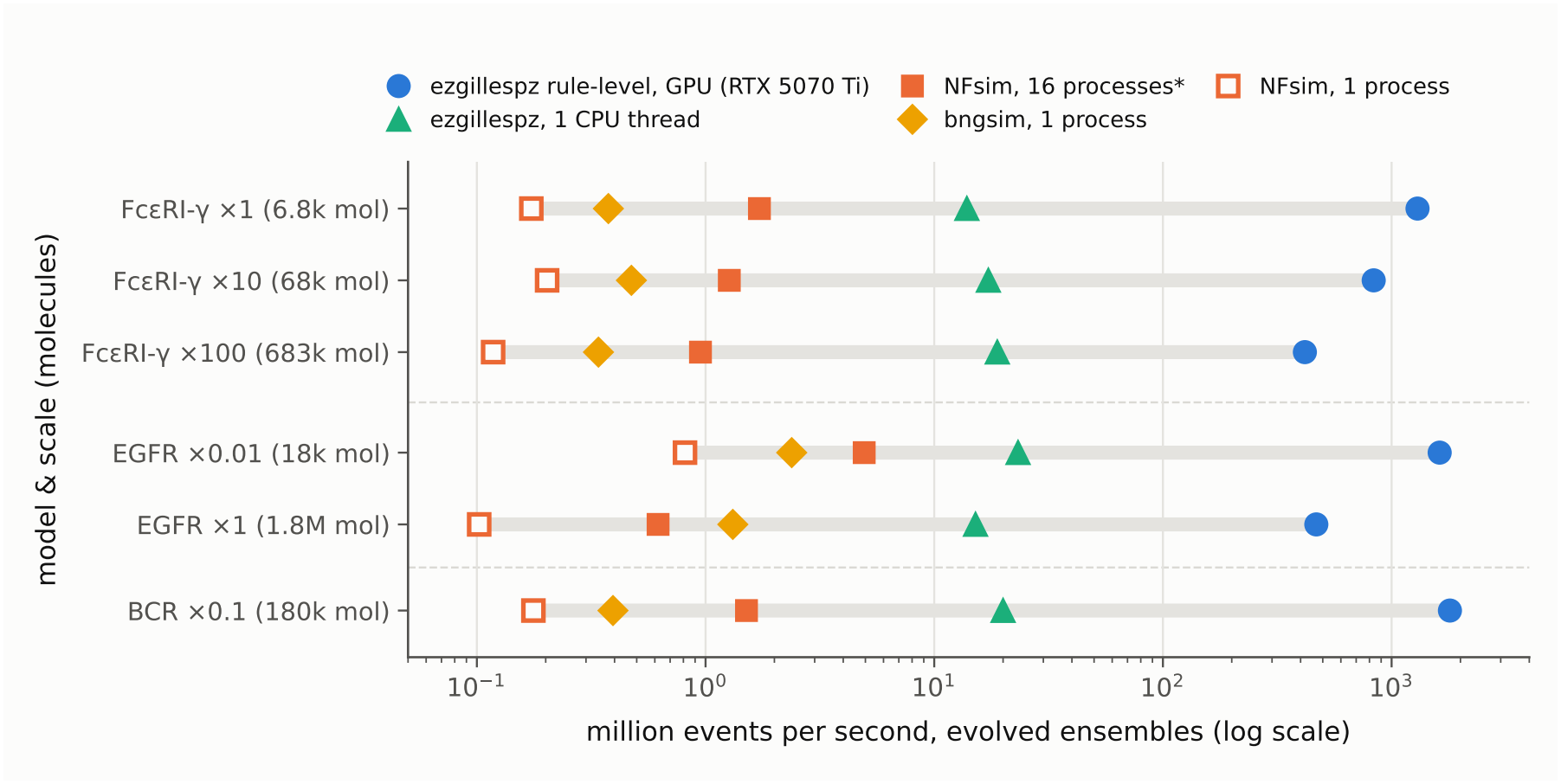
Network-based and network-free throughput across scaled models. Million events per second on evolved ensembles for three models of Gupta and Mendes (2018) (Fc*ε*RI-*γ*, 3,744 species and 58,276 reactions; EGFR, 356 and 3,749; BCR, 1,122 and 24,388) with molecule counts scaled at fixed rate constants (exact values in Table S15). Single-thread markers compare one NFsim process, one bngsim process and one CPU thread of our faster kernel (compact or rule-level); whole-machine markers compare 16-process NFsim (*9 processes on EGFR ×1 due to memory) with 64,000 GPU rule-level trajectories. AMD Ryzen 7 9700X and NVIDIA RTX 5070 Ti.

On a single CPU thread, the faster of our compact and rule-level kernels reached 13.9–23.3 million events per second, running 29–162 times faster than one NFsim process and exceeding even 16-process NFsim on every configuration (Figure 7, Table S15). As EGFR molecule counts rose 100-fold, single-process NFsim throughput dropped nearly eightfold from 0.81 to 0.10 million events per second (still falling 2.6-fold even with the state held fixed in a 100-fold larger volume; Supplementary Section S5.12), whereas our single-thread throughput stayed within 13.9–23.3 million events per second across every configuration. On the whole machine, the GPU rule-level kernel reached 417.6 million to 1.80 billion events per second, or 328–1,192 times the throughput of 16-process NFsim, with event counts matching within 0.6%.

Comparing our own two kernels on the same GPU (64,000 trajectories) shows that evaluating rates per rule incurs little overhead and is often faster than the compact reaction-level kernel (Table S16). Whenever trajectories held more than about 30 species at once (Fc*ε*RI ×1, ×10, ×100 and EGFR ×1, holding 32–287 species per trajectory), the rule-level kernel beat the compact kernel by 1.2–3.6 times because updating 22–39 rule rates costs less than maintaining partial propensities across many populated species. The compact kernel ran faster (by 1.1–2.1 times) only on the three sparsest configurations (EGFR ×0.01, BCR ×0.01 and BCR ×0.1), where each trajectory held just 10–16 species at once. Both kernels used their automatic default GPU array layouts, which stayed within 6% of the fastest tested layout on every configuration (Table S16).

### 4.4 On-the-fly throughput against NFsim, KaSim and RuleMonkey

To evaluate on-the-fly performance across a broad model library, we compared the rule-level kernel against NFsim on the 85 models from our 120-model BioNetGen benchmark subset that both tools completed from initial state to end time (Figure 8a; Section 2.2, Supplementary Section S5.7, Table S12). Because our engine counts rejected rule applications as null events, we compare whole-machine trajectories completed per hour rather than raw events per second (Methods). Across all 85 models, the 16-thread CPU kernel completed a geometric mean of 63.4 times as many trajectories per hour as 16-thread NFsim (range 7.1–1,386), and a single GPU added roughly a fivefold further gain to reach 327 times NFsim (range 28–4,505). Speedups were similar on the 12 models from RuleHub’s published-models collection (geometric means of 87 on CPU and 325 on GPU, or 65 and 244 counting multi-variant families once) and grew strongly with initial molecule count (Figure 8a, Supplementary Section S5.8).

**Figure 8:**
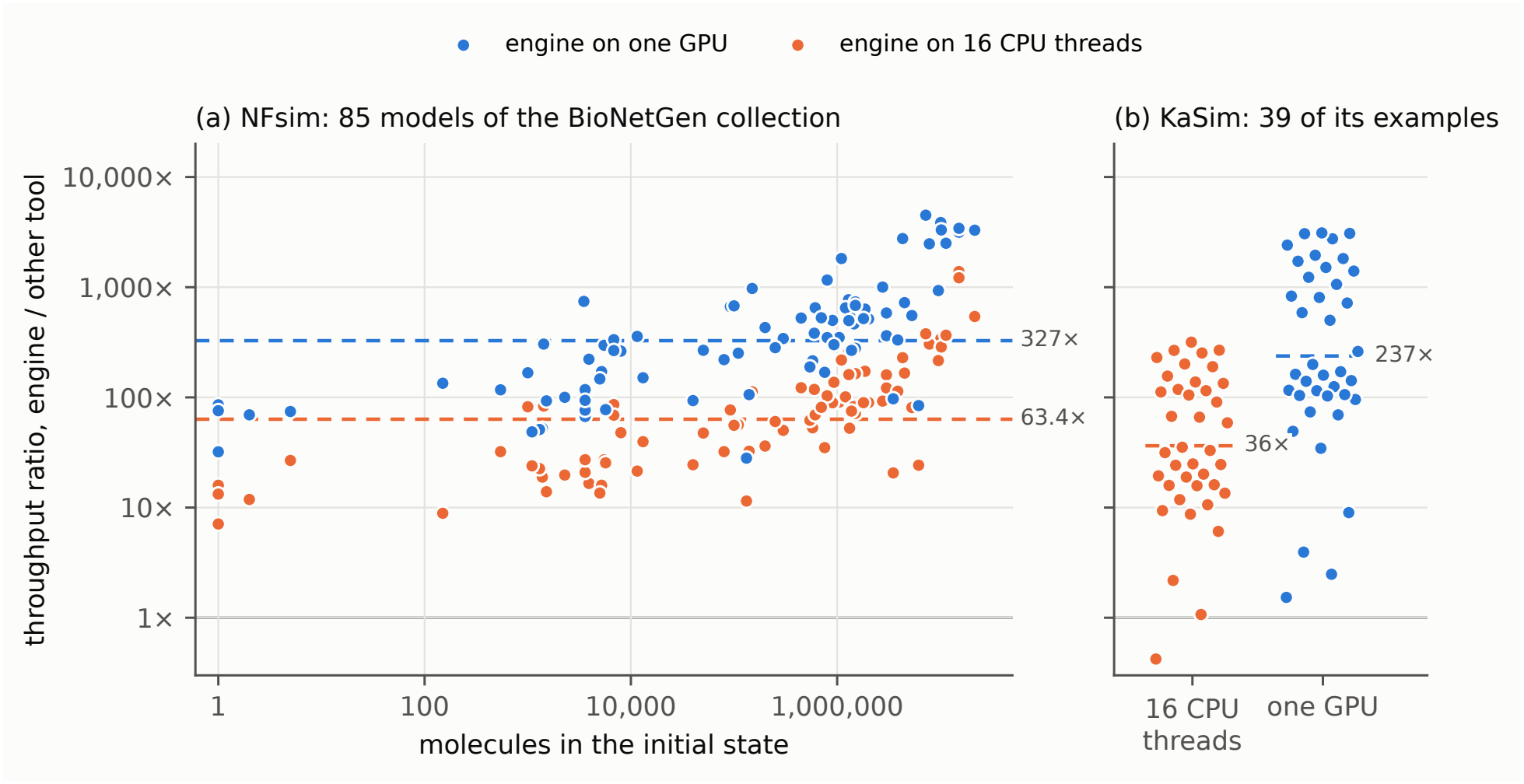
On-the-fly rule-level throughput relative to NFsim and KaSim on 16 CPU threads and GPU. (a) Trajectories per hour relative to 16-thread NFsim across 85 BioNetGen collection models versus initial molecule count (McMillen_2002 starts at zero molecules and is plotted at 1). (b) Events per second relative to 16-thread KaSim across 39 translated KaSim examples (horizontal jitter for visibility). Dashed lines show geometric means. AMD Ryzen 7 9700X and NVIDIA RTX 5070 Ti.

Unseen species proved rare across these 85 models. In 16,384-trajectory GPU runs (up to 90 s per model), a median of only 3.0 × 10*^−^*^6^ events required a new dictionary entry (range 6.9 × 10*^−^*^7^– 5.1 × 10*^−^*^4^, with a median of zero in the final quarter of each run), and dictionary fills consumed less than 0.05% of runtime at the median (at most 1.0%; Table S12). By contrast, profiling NFsim on five configurations of Figure 7 and the T-cell receptor model below showed that NFsim spent 70–83% of its time on rule application and pattern matching versus 3–9% on reaction selection (a lower bound of 35–73% even if all profiler overhead is charged to graph operations; Supplementary Section S5.11). Most of NFsim’s runtime thus goes into graph operations that our rule-level kernel executes only once in a median of about 330,000 events.

Benchmarks against KaSim (Boutillier et al., 2018) showed a similar advantage on 39 translated Kappa example models (Figure 8b, Supplementary Section S5.6). After statistical verification, the rule-level kernel achieved a geometric mean of 36 times KaSim’s throughput on 16 CPU threads (trailing KaSim on only one model) and 237 times on GPU (trailing on none). None of these 39 examples polymerizes indefinitely, as KaSim’s polymerization example translated to an infinite rate.

We also benchmarked RuleMonkey (Colvin et al., 2010) on an initial 10-model subset of the BioNetGen collection with directly measured whole-machine NFsim throughputs (Methods, Supplementary Section S5.9, Table S13). RuleMonkey completed nine models within the per-model time limit, while all 16 of its processes timed out at 10,742 s on MTORC1_assembly_v3 (which both NFsim and ezgillespz completed). Across those nine models, RuleMonkey ran at a geometric mean of 0.28 times NFsim’s throughput (range 0.12–0.57, trailing NFsim on every model), whereas our rule-level kernel outpaced RuleMonkey by geometric means of 224-fold on 16 CPU threads (range 58–671) and 1,015-fold on GPU (range 299–3,148; start-up excluded). We did not benchmark Simmune (Meier-Schellersheim et al., 2006; Angermann et al., 2012), which targets spatially resolved reaction–diffusion simulations with time-stepping dynamics through its visual and SBML-multi interfaces rather than well-mixed exact SSA trajectories of BNGL models.

The T-cell receptor model of Chylek et al. (2014), whose network BioNetGen cannot generate, directly tests the on-the-fly rule-level kernel against NFsim (network-based simulators cannot run it). Before timing, 4,096 of our trajectories agreed with 64 NFsim runs across 20 observables at 100 s (largest |*z*| = 2.49; event counts within 0.4%). Without compaction, 512 trajectories discovered nearly 900,000 distinct species over 0–100 s with a new dictionary entry needed every 500–1,600 events (Supplementary Section S5.3), whereas automatic compaction (now the default) discarded unpopulated entries and levelled dictionary size at about 250,000 species for 4,096 trajectories and 620,000 for 16,384 (Table S11). Over 50–100 s (uncompacted, dictionary growth included), 16 CPU threads reached 54.8 million events per second versus 1.26 million for 16 NFsim processes (43-fold). One GPU thread per trajectory was slower than the CPU at 40.3 million events per second (32-fold over NFsim), but assigning 8 cooperative GPU threads per trajectory (Section 2.1) raised GPU throughput to 92.4 million events per second versus 1.38 million for NFsim (67-fold) while staying bit-identical.

The on-the-fly rule-level kernel also runs natively on Apple Metal GPUs, including cooperative multi-lane execution and software double precision for functional, local and energy rate laws. Across seven network-free benchmarks on an Apple M5 Pro, Metal ran up to 2.82 times faster than the chip’s 15 CPU threads with bit-exact parity on every case, reaching 1.46 billion events per second on ft_local_functions, 592 million on energy_allostery_mwc, 395 million on EGFR ×1 and 316 million on BCR ×0.1 (Supplementary Section S4.5).

### 4.5 Aggregation through the gel point

In aggregating systems, unseen species arise frequently and the rule-level kernel on the fly falls behind NFsim. Consider the trivalent ligand, bivalent receptor model (TLBR) (Goldstein and Perelson, 1984; Yang et al., 2008; Sneddon et al., 2011), where trivalent ligands bind bivalent receptors strictly between distinct complexes, forming tree aggregates. Below the gel point (Goldstein and Perelson, 1984), small trees still have so many isomers that roughly one event in ten met an unseen species even after millions of events, leaving the 16-thread rule-level kernel 2.8–5.9 times slower than 16 NFsim processes at 750 and 3,000 molecules (with 90–95% of time in the rule engine). Above the gel point, a giant aggregate changes at nearly every event. On an Apple M1 Pro laptop (Methods), rule-level throughput collapsed from 2,130 events per second at 50 molecules to 270 at 100 and just 9.7 events per second at 200, compared with 0.24–0.50 million events per second for one NFsim process (a 25,000-fold gap at 200 molecules). Filling each reaction-dictionary entry requires canonically labelling every possible product of the giant aggregate, which took 0.14 ms per tree at 122 molecules and 7.0 ms at 230.

For aggregating systems, the modeller can explicitly select the graph store (Section 2.1), whose per-event cost does not depend on the number of distinct complexes. Like NFsim, it tracks individual molecules, bonds, complex labels and pattern match lists directly, while keeping Section 4.1’s fixed-point rate law and bit-exact CPU–GPU reproducibility (Supplementary Section S5.10). Its rule scope is narrower: reactant patterns must be a single molecule or two molecules joined by one bond, and rules may only bind, unbind or change internal states on a fixed molecule pool without closing rings (unsupported models are refused at load time). Because every aggregate is therefore a tree, binding merges two complexes by relabelling only the smaller one, and unbinding searches alternately from both ends of the broken bond until one side empties, scaling with the smaller fragment rather than the giant gel. On GPUs, searches exceeding 64 molecules are finished cooperatively by all 32 warp threads so one long traversal cannot stall its warp (Supplementary Section S5.10).

Across 23 configurations of seven aggregating models below and above the gel point (50–8,000 molecules), the graph store agreed with NFsim in all 108 observable comparisons and scaled far better with aggregate size (Figure 9, Table S14, Supplementary Section S5.10). Past the gel point, single-process NFsim throughput fell 14-fold on TLBR (50 to 3,000 molecules) and 39-fold on ft_tlbr with tenfold binding rate (80 to 8,000 molecules), whereas one graph-store CPU thread fell only 2.4- and 3.1-fold, reaching 5.5 and 13.5 times NFsim’s throughput on the two largest gels (and up to 93 times faster on a branched polymer holding about 90% of molecules in one gel; Supplementary Section S5.10). On the whole machine across all 23 configurations (Figure 9b), the graph store beat 16 NFsim processes by 1.2–16 times on 16 CPU threads and 7.3–48 times on GPU, with the GPU gain coming from ensemble concurrency (about 1,000 events per second per trajectory across 65,536 trajectories). The graph store also runs natively on Apple Metal GPUs with cooperative warp searches intact, running up to 2.78 times faster than 15 CPU threads on an Apple M5 Pro across four gelation benchmarks while staying bit-exact with CPU and CUDA (Supplementary Section S4.5).

**Figure 9:**
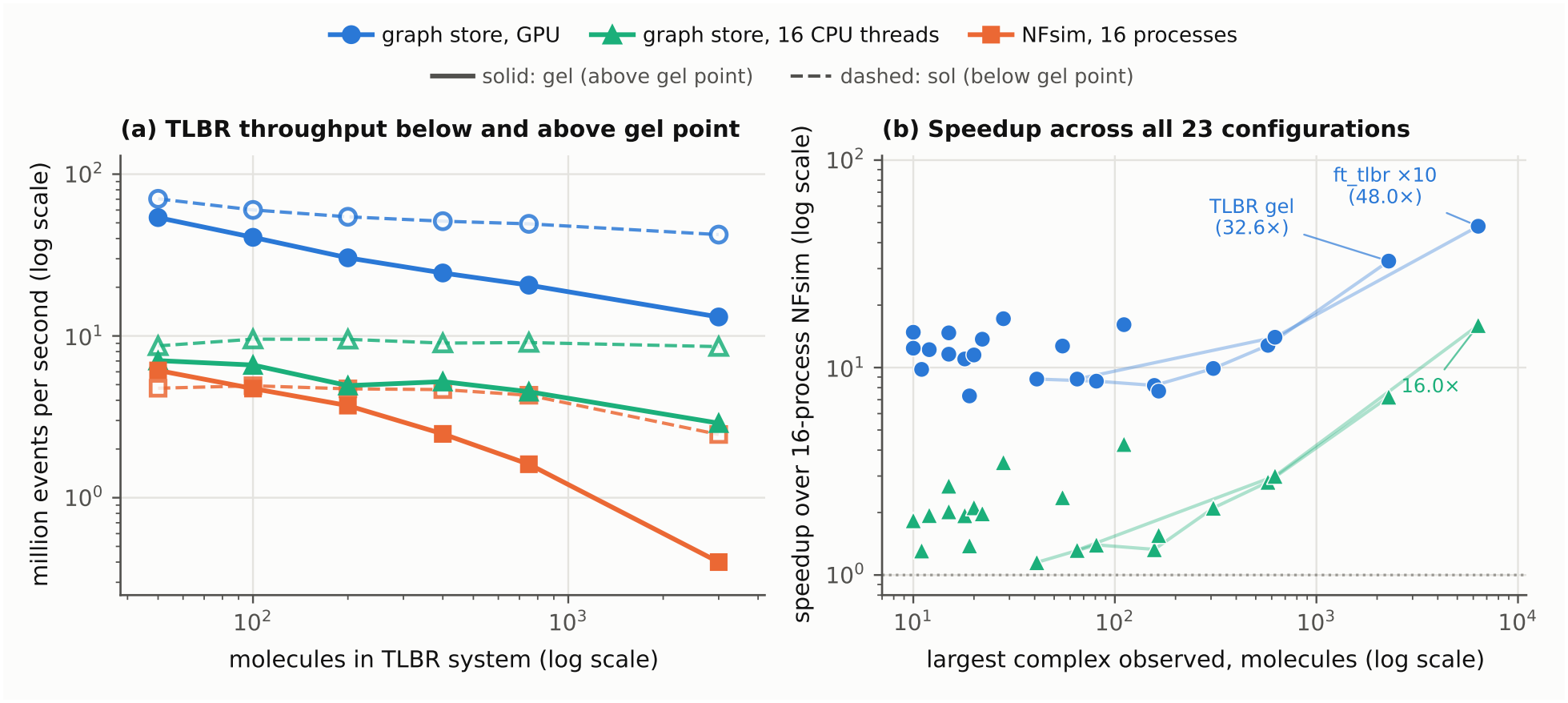
Graph store and NFsim throughput on aggregating models below and above the gel point. (a) Whole-machine throughput (million events per second) versus system size on TLBR below (sol, dashed) and above (gel, solid) the gel point for 16 NFsim processes, 16 graph-store CPU threads and the GPU graph store (65,536 trajectories, 32,768 at 3,000 molecules). (b) Whole-machine speedup over 16-process NFsim versus largest complex observed across all 23 configurations of seven aggregating models (exact values in Table S14); light lines connect the TLBR gel and ft_tlbr ×10 scaling series. AMD Ryzen 7 9700X and NVIDIA RTX 5070 Ti.

## 5 Discussion

Across nearly three orders of magnitude in network size, ezgillespz accelerates exact stochastic simulation using both network-based and network-free methods on CPUs as well as NVIDIA and Apple GPUs. On the CPU, 16-thread compact-kernel throughput varied by only 2.1-fold across networks of 65 to 58,276 reactions, whereas pSSAlib’s SPDM and bngsim varied by factors of 47 and 234 (Section 3.3); on the GPU, concurrency added a further 3.4–21.8-fold gain on BioNetGen networks (Section 3.4), and the engine similarly outpaced COPASI, libRoadRunner and JumpProcesses on curated SBML models (Section 3.5). Across public rule-based collections, the rule-level kernel on the fly outpaced NFsim by geometric means of 63.4-fold on CPU and 327-fold on GPU, with comparable gains over KaSim and RuleMonkey (Section 4.4). Each core element contributes directly. The compact state keeps per-trajectory memory and work proportional to present species, allowing 256,000 Fc*ε*RI-*γ* trajectories in one consumer-GPU ensemble (Section 3.1). Fixed-point 64-bit arithmetic exceeds double-precision choice accuracy without rounding drift, runs faster than single precision on consumer GPUs and guarantees bit-exact CPU–GPU identity (Section 3.2). The ensemble-shared dictionary confines graph operations to unseen species and reactant pairs, which occurred once in a median of about 330,000 events across the collection (Section 4.4). Where both kernels could run the same model on GPU, the rule-level kernel was up to 3.6 times faster than compact and at worst 2.1 times slower on the three lowest-occupancy cases (Section 4.3), so whether a network can be generated need not dictate simulation performance. For aggregating systems past the gel point, where unseen species arise at nearly every event, the graph store replaces the dictionary with a molecule-and-bond graph whose tree updates scale with the smaller fragment (Section 4.5).

Several aspects of this design depart from prior simulators. To our knowledge, no earlier partial-propensity method restricts per-trajectory state to present species via a presence bitmap or runs on GPUs: Bortz et al. (1975) used compact lists with swap-with-last removal over events rather than species, on-the-fly generators retain every species ever created, and Komarov and D’Souza (2012) considered PDM on GPUs before choosing an optimized direct method. Similarly, a recent GPU solver planned for Lattice Microbes v3.0 (Parvez and Luthey-Schulten, 2026) stores the shared stoichiometry and dependency graph in compressed sparse row format and generalizes Komarov and D’Souza (2012)’s hierarchical search into a warp-per-trajectory 32-ary propensity tree, eliminating dense species-by-reaction model tables while remaining reaction-centered with a full reaction-propensity array and 32 threads per trajectory.

Fixed-point rates have precedents in kinetic Monte Carlo (Schulze, 2008), fixed-timestep FPGA simulation (Salwinski and Eisenberg, 2004) and GPU molecular dynamics (Le Grand et al., 2013; Eastman et al., 2017), whereas published SSA precision studies compare floating-point formats (Mauch and Stalzer, 2011; Vilar and Saiz, 2026). For example, Kimpson et al. (2026) recommended single precision for reaction choice after testing species counts on models whose rarest reactions held about 10*^−^*^3^ of total propensity; on ExMISA, whose slowest reactions sit near 10*^−^*^7^, single precision kept mean counts within 2 standard errors while inflating state switching by 12% (Section 3.2), showing that SSA precision tests must evaluate rare-reaction rates alongside mean counts. In addition, unlike Lattice Microbes (Hallock et al., 2014) and MCell4 (Husar et al., 2024), which reproduce prior versions bit for bit on the same device class, integer arithmetic makes both NVIDIA CUDA and Apple Metal GPUs reproduce CPU trajectories identically (verified across 85 three-way cases spanning all engine families; Table S2), turning any cross-device difference into an immediate bug signal.

This design extends to non-CUDA and FP64-free GPUs. Floating-point SSA simulators have stayed tied to CUDA workstations because they require either native double-precision throughput or inaccurate single precision. Combining a compact state with 64-bit fixed-point propensities and integer clocks removes hardware double precision from the inner event loop. Any GPU backend then needs only 64-bit integer arithmetic, standard bit intrinsics and warp- or SIMD-group reductions, with software IEEE-754 double precision needed only for functional or energy rate laws. The same architecture therefore applies beyond NVIDIA CUDA to Apple integrated GPUs and to AMD ROCm/HIP, Vulkan and WebGPU. A clean backend abstraction also paid off in both directions: Metal-motivated improvements in the compact-kernel redesign flowed back into shared code, speeding up Apple Metal (1.73-fold geometric mean), two NVIDIA CUDA GPUs (1.16–1.23-fold) and two CPUs (1.13–1.17-fold) without changing a single trajectory (Section 3.4, Table S7).

Among network-free and on-the-fly methods, the rule-level kernel reconciles trade-offs that previously favored different tools on different models. Early on-the-fly generators, beginning with Faulon and Sault (2001) and Moleculizer (Lok and Brent, 2005), sparked debate over generate-first versus on-the-fly simulation (Blinov et al., 2005) and were followed by BioNetGen’s on-the-fly mode (Faeder et al., 2009), Smoldyn (Andrews, 2017) and MØD (Herrera Machado et al., 2025); all expand every reaction of each newly populated species, so per-event cost grows with the discovered network. The rule-level kernel instead combines the population counts of hybrid particle/population simulation (Hogg et al., 2014) with the rule-level rate law of Yang and Hlavacek (2011) and RuleMonkey (Colvin et al., 2010), tracking every encountered species automatically, filling dictionary entries only for reactant combinations that actually fire and sharing one dictionary across the ensemble (Section 4.2). Earlier CPU benchmarks split along network size versus molecule count: Gupta and Mendes (2018) found SPDM fastest at high molecule numbers, Hogg et al. (2014) found NFsim faster than BioNetGen, and Creamer et al. (2012) found network-free simulation faster than on-the-fly generation. Reducing network-size scaling in the compact kernel and per-event graph work in the rule-level kernel made ezgillespz faster than both classes on the same models (Figure 7). Between ezgillespz’s own network-free kernels, unseen-species frequency governs the choice: the rule-level kernel dominates where unseen species are rare, whereas the graph store, keeping NFsim’s explicit representation (Sneddon et al., 2011), is required past the gel point (Sections 4.4–4.5).

Why a trajectory populates so few of a rule-based model’s possible species, and when that sparsity breaks down, reflects two distinct regimes of combinatorial dynamics. In the Fc*ε*RI signalling network, Faeder et al. (2005) showed that variation in protein concentrations and rate constants concentrates mass and reactive flux into a small fraction of possible complexes and pathways across wide parameter ranges, while shifting which subset is active under perturbation so that statically reduced networks lose predictive accuracy. Retaining the full rule set while paying memory and per-event work only for currently populated species exploits this dynamical restriction without giving up generality. By contrast, in a domain-resolved yeast protein interaction network with independent binding sites, Deeds et al. (2012) showed that although finite copy numbers and log-normal abundances restrict any single cell to small complexes and a tiny fraction of the 10^30^–10^40^ reachable species at any instant, independent trajectories undergo compositional drift, continually sampling disjoint sets of larger complexes. Without conditional assembly rules, allostery or cooperativity to channel complexes into narrow pathways, an ensemble-shared species dictionary grows continually as trajectories drift, as observed in our uncompacted T-cell receptor runs (Section 4.4) and polymerizing gels (Section 4.5), making dictionary compaction or the graph store necessary.

A natural question is why large signalling networks warrant exact stochastic simulation when bulk cellular protein counts can reach 10^4^–10^6^. Discrete stochasticity remains essential in two biological regimes. First, signalling frequently depends on low-copy bottlenecks, limiting scaffold complexes, or localized subcellular compartments (such as signalling endosomes, membrane microdomains and dendritic spines of volume 0.01–0.1 pL), where small molecule numbers drive switching noise and cell-to-cell heterogeneity. Second, once multi-site modification and multiprotein assembly are represented explicitly in rule-based models, even abundant protein pools fragment across thousands or millions of distinct molecular states, leaving most populated complexes at copy numbers of one or a few molecules where continuum ODEs fail. In this context, enumerated SBML cascades such as those in Table 5 serve as standardized benchmark topologies bridging conventional pathway models and ungeneratable rule-based models. More broadly, researchers have historically defaulted to ODE approximations for large biochemical networks largely because exact SSA was prohibitively slow rather than because molecular noise was negligible. When exact stochastic ensembles run at hundreds of millions to billions of events per second on consumer hardware, exact SSA becomes competitive with deterministic ODEs for parameter estimation, single-cell heterogeneity studies and large-scale cellular models.

The engine has several limits. First, per-trajectory memory scales with populated species, so models holding thousands of species simultaneously per trajectory approach full PDM memory again. GPUs also require sufficient parallel work: on the Schlögl model the GPU needed about 768 trajectories to match 16 CPU threads (Section 3.4), and on the T-cell receptor model it required 8 cooperative threads per trajectory to outpace the CPU (Section 4.4). In addition, the compact kernel’s GPU firing step reaches only 7.8% of peak memory bandwidth due to scattered accesses, suggesting room for further layout improvement.

Second, fixed-point arithmetic rounds rate constants to the common scale, by up to 5.8 × 10*^−^*^6^ at engine-chosen scales and more when higher total propensities force a coarser scale. Thinning reduces constant rounding to about 10*^−^*^19^ at small speed cost, though functional rate-law thinning is currently implemented only in the compact kernel, and models whose rate constants exceed 64-bit dynamic range are refused at load time.

Third, language coverage remains incomplete. The SBML reader refuses time-dependent kinetic laws, rate and algebraic rules, delayed events and parameter-assigning events, requiring Chen’s ErbB model to run with its stimulus active from *t* = 0 (Section 3.5). The rule-level kernel supports synthesis, deletion, functional and local rate laws, and energy patterns, but refuses compartments (Harris et al., 2009) (32 of the 45 refused collection models) and rules with three or more reactant patterns (Section 2.3); compartmental models are thus the largest unsupported class. Finally, the graph store covers only binding, unbinding and state changes on a fixed molecule pool without ring closure.

Practical large-ensemble simulation on consumer NVIDIA and Apple GPUs opens four immediate applications. First, it supports exact stochastic simulation of large mechanistic signalling pathways (and potentially whole-cell-scale models) at near-constant per-event cost. Second, it powers weighted-ensemble rare-event sampling (Huber and Kim, 1996; Zwier et al., 2015; Donovan et al., 2013; Saglam and Faeder, 2022), for which the package includes a single-launch GPU loop to be described separately. Third, it accelerates parameter inference from single-cell data, where bit-exact CPU–GPU identity allows any GPU result to be audited trajectory by trajectory on a CPU, complementing differentiable JAX-based SSA frameworks such as stochastix (Mottes et al., 2026) that target gradient-based optimization on smaller reaction networks. Fourth, it makes long stationary averages over many trajectories practical. Fast exact simulation of intracellular networks also addresses a central computational bottleneck of composite multiscale models and biological digital twins (Alber et al., 2026), either by retaining mechanistic stochastic detail directly or by generating exact training ensembles for machine-learning surrogates.

By combining a present-species partial-propensity state, 64-bit fixed-point arithmetic and an ensemble-shared species and reaction dictionary, ezgillespz runs hundreds of thousands of exact trajectories of networks with tens of thousands of reactions on a single consumer GPU with bit-exact CPU reproducibility, while accelerating rule-based models tens- to hundreds-fold over existing network-free simulators and extending exact GPU simulation through gelation via the graph store. The cost of stochastic simulation in signalling systems thus depends far less on the total size of the reaction network than on how many species a trajectory populates and how many trajectories a study requires.

## 6 Methods

### Software

Version 0.1.0 of ezgillespz is a Python package whose kernels sit behind a shared backend abstraction. The kernels compile from Python with Numba 0.68.0 (Lam et al., 2015) for CPUs and numba-cuda 0.30.4 for NVIDIA GPUs. For Apple GPUs, the Metal backend combines a Python-to-Metal Shading Language translator with direct Metal emitters for the reaction-level, rule-level and graph-store kernels. Its Objective-C runtime provides a bounded buffer pool with least-recently-used eviction, safe IEEE rounding (MTLMathModeSafe) and software double-precision routines for functional and energy rate laws. Generated networks are read from BioNetGen .net files, rule-based models from BioNetGen XML, and SBML models via libsbml into the same network form, including time- and species-comparison-triggered events. Pattern matching, rule application and canonical labelling for the rule-level kernel are handled by rbe, a bundled Rust library. Engine construction selects a kernel by name or by Section 2.1’s automatic thresholds (compact default; Supplementary Section S6 gives minimal usage examples); all benchmarks here name each kernel explicitly.

### Hardware

CPU and NVIDIA GPU benchmarks ran on a desktop with an AMD Ryzen 7 9700X (8 cores, 16 hardware threads) under Windows 11, equipped with an NVIDIA GeForce RTX 5060 (8 GB) for early tests and an RTX 5070 Ti (16 GB) from 9 October 2026 (RTX 5070 Ti unless stated). Metal runs used an Apple M5 Pro (16 GPU cores, 15 CPU cores, macOS 27.0.1–27.2.1, Python 3.14.6, NumPy 2.4.6). Initial-state reaction-level sweeps took medians of five warmed paired repeats over about 2,000 events per trajectory for up to 32,768 trajectories within a 2 GB workspace (down to 4,381 for reaction-centered Fc*ε*RI-*γ*). Interleaved paired evolved compact, network-free and buffer-pool benchmarks took 3–5 repeats after warm-up (Supplementary Section S4.5). Three-way parity and compact-kernel spillover benchmarks also used a Linux cluster with NVIDIA RTX 2080 Ti (11 GB) and RTX A4500 (20 GB) GPUs and Intel Xeon Gold 5218 CPUs (16 threads, Python 3.11.10, Numba 0.68.1, numba-cuda 0.30.4). The TLBR rule-engine profile, above-gel-point timings and canonical-labelling times (Section 4.5) ran on an Apple M1 Pro laptop; selected validation checks ran in a 2-core cloud container; and NFsim profiling ran on a Linux server with an Intel Xeon Gold 5118 (24 hardware threads). KB and GB denote binary units (2^10^ and 2^30^ bytes).

### Benchmark networks

The four test sets appear in Table 2, with Section 3’s eight networks listed by file name in Table 3. Among them, multisite_phos is NFsim’s five-site phosphorylation model, erk_activation is the ERK model of Kochańczyk et al. (2017) from Lin et al. (2019), and metapop_sir_100 (from bngsim (Hlavacek, 2026)) simulates an epidemic across 100 cities on a ring starting from 10 infected individuals in one city. In Figure 7, Fc*ε*RI ×1, ×10 and ×100 scale Fc*ε*RI-*γ* molecule counts by 1, 10 and 100 while fixing all rate constants, with EGFR and BCR (24,388 reactions) scaled identically following Gupta and Mendes (2018).

Section 4’s bundled collection comprises the 895 models of bngsim’s BioNetGen parity suite (Hlavacek, 2026) (BNGL-Models 376, RuleHub 339, RuleMonkey 130, BNGL library 49, curated 1) plus one internal test model, drawn from pinned commits of RuleHub (https://github.com/RuleWorld/RuleHub), RuleMonkey (Colvin et al., 2010) and the BNGL-Models repository (https://github.com/wshlavacek/BNGL-Models). Because it combines published models with tutorials, fitting variants and test cases, BioNetGen 2 generates networks for 803 models (679 distinct families); by origin, 312 of 803 (74 of the 120 timed against NFsim) come from BNGL-Models my_models, and 87 of 803 (18 of 120) come from RuleHub’s published-models folder. Because the 120 models were selected for work per trajectory with variants counted separately, they do not constitute a uniform sample of the collection.

### Throughput

On generated networks, a *segment* advances every trajectory by the same simulated time (possibly across multiple GPU launches). Unless noted (initial-state comparisons in Supplementary Section S4.2), evolved ensembles first ran 20 segments of about 5,000 initial-state events per trajectory before timing over one evolved segment of about 5,000 events; stimulus-response timings (Section 2.4) timed the 20 segments directly (90,000 to 1.2 million events per trajectory) and passed the same identity and agreement checks. Generated-network NVIDIA GPU throughputs (Figure 4, Table S5, stimulus response) used commit 639155c, while desktop CPU and comparator timings used earlier runs on the same machine (commit c5719a9, and afb31c4 for stimulus-response bngsim). SBML benchmarks used commit cf4d240, and Metal and cross-platform benchmarks used commit 2a302f3 and archived development builds (Supplementary Section S4.5); every archived results file records its exact commit hash. Across two repeated runs at commit 639155c an hour apart on Windows 11, GPU throughputs agreed within 4% and bngsim within 10%, while our CPU kernels varied by factors of 0.64–1.84. We did not isolate the cause of this host-side CPU variance (such as operating-system thread scheduling, background tasks or thermal state). Because the reported c5719a9 CPU throughputs were highest among all three timings on five networks and within 7% of highest on the other three, the reported GPU-to-CPU ratios are conservative.

At segment or launch boundaries, partial waiting times are discarded and redrawn, leaving an exponential process unchanged by memorylessness. Under our discrete draw, a waiting time spanning a boundary combines two or more draws (removing the 17.3-mean cap) yet stays within 3.4 × 10*^−^*^7^ mean waiting times of the exponential law in Wasserstein-1 distance per reachable boundary, improving on a single draw unless the boundary falls within 10*^−^*^3^ mean waiting times of the preceding event.

Every throughput reports the best of 3 timed segments with model loading, compilation and NFsim molecule initialization untimed. Our CPU kernels used 16 threads, and bngsim 0.16.0 (Hlavacek, 2026) ran 16 processes. pSSAlib 2.0.0 (Ostrenko et al., 2017) ran 16 SPDM processes under Windows Subsystem for Linux, writing to the Linux file system and cancelling fixed per-run cost via two run lengths. It was compiled with default -O2 and has no tunable method parameters, with SPDM outperforming PSSA-CR on all seven networks (Supplementary Section S4.6). NFsim 1.14.3 (bundled with BioNetGen) ran 16 processes (9 on EGFR ×1 due to memory) with default flags, which permit intra-complex binding (blocking it changed per-event time by −17% to +11% in a side test). Figure 7 evolved ensembles for 200 segments before timing over the next 200 segment lengths. GPU ensembles used 64,000 trajectories unless noted, while Figure 4 and Table S5 report the best over 1,000–256,000.

### SBML benchmark

The seven BioModels of Section 3.5 were converted into discrete molecule-count models whose kinetic laws act as propensities: reversible net laws were split into forward and reverse directions, stoichiometry-2 mass-action reactants received falling factorials *n*(*n* − 1), unchanging boundary species became parameters, assignment rules were inlined and initial amounts were rounded to integers. Four models were scaled down in molecule count to keep comparators affordable, Chen’s model ran with its stimulus active from *t* = 0 (both our engine and SBMLImporter.jl refuse time-stepped rate changes; Supplementary Section S4.7), and Huang and Ferrell (1996) was omitted because its 4 pL volume fires about 10^9^ events per simulated second. Unscaled deterministic ODE trajectories of every converted model matched the original within 0.25% of peak species amount. Before timing, pooled two-sample *z*-tests compared 1,000 trajectories per comparator against 10,000 of our per-model kernel (compact on Chen), passing all 47 comparisons (40–120 means each, largest |*z*| = 3.31).

After loading and compilation, our engine timed ensembles doubling from 64 trajectories on 16 CPU threads (up to 262,144) and 1,024 on GPU (up to 65,536) until reaching 15 s; GPU figures take the higher of two runs (the second starting at 16,384 on Kholodenko, Markevich and Schoeberl). COPASI 4.49 (build 312, direct method) (Hoops et al., 2006) and libRoadRunner 2.11.0 (gillespie) (Welsh et al., 2023) ran as 16 processes. JumpProcesses 10.2.0 (SciML, 2026) (SortingDirect, Julia 1.12.7, 16 CPU threads) read models via SBMLImporter.jl 4.3.0 (https://github.com/sebapersson/SBMLImporter.jl) and Catalyst 17.1.0 (Loman et al., 2023), reporting the faster of general rate laws and recognized mass-action jumps; because SBMLImporter.jl 4.3.0 emitted *k*(*A* − 1)^2^ instead of *kA*(*A* − 1) for stoichiometry-2 reactants (fixed in 4.4.0 after our report), those reactions (two in Schoeberl, seven in Chen) were rebuilt using the literal propensity. Comparators ran for roughly 30 s (up to 100,000 trajectories), with fixed per-trajectory overhead measured at *t*_end_ = 10*^−^*^9^ and subtracted (0.8 ms to 6.8 s for COPASI; at most 2.1% for the others); comparator events per second equal trajectories per second times our mean events per trajectory.

### Network-free speed benchmark

The 120 collection models comprised the 100 highest-work and 20 highest-species models (85 public models completed in both tools; Supplementary Section S5.7). Each ran from initial state to its first simulation command’s end time (300 s cap, compilation untimed) using 16,384 GPU trajectories, 4,096 CPU trajectories on 16 threads, and 16-thread NFsim (-cb -bscb, truncating and extrapolating runs exceeding 2 × 10^7^ events). Whole-machine trajectories per hour equal events per second divided by events per trajectory for our engine, and concurrent processes fitting in memory divided by CPU time per trajectory for NFsim (direct whole-machine measurements on 29 models gave a geometric mean of 0.92 times the CPU-time estimate; Supplementary Section S5.8). Because our engine counts rejected rule applications as null events and NFsim runs were truncated and extrapolated above 2 × 10^7^ events, per-trajectory event counts agreed within 10% on 59 of the 85 models and differed by up to 6.6-fold on the rest. RuleMonkey 3.13.0 (Colvin et al., 2010), accessed via bngsim 0.19.0 (Hlavacek, 2026) with strict-BNGL same-complex-binding blocking enabled, was timed on the same desktop across the first 10 models of a 31-model collection subset using 16 parallel processes (14 on Rag_Ragulator_assembly_v4) with a per-model wall-time limit of max(3,600 s, 8 × NFsim wall + 600 s), comparing start-up-excluded trajectories per hour against measured whole-machine NFsim throughputs and the reference ezgillespz CPU and GPU runs (Supplementary Section S5.9). T-cell receptor speeds measure events per second over 50–100 s including dictionary growth.

### Profile of NFsim

Because NFsim 1.14.3 lacks a profiler, we built NFsim’s development source with -profile, defining graph operations as firing time minus observable updates. Each model ran about 5 × 10^6^ reactions from *t* = 0 with identical seeds across the profiled and unprofiled development builds and NFsim 1.14.3. Unprofiled development runs took a median of 1.16 times as long per event as 1.14.3 on Figure 7 (range 1.09–1.23) and 1.21 times on the collection; BCR timed out, and 15 of 85 collection models failed to profile (13 hitting NFsim 1.14.3’s molecule cap).

### Gel-point benchmark

On the Ryzen 7 9700X and RTX 5070 Ti, each configuration burned in for 5*/k*_off_ before timing over min(2 × 10^5^ NFsim events, 120 s NFsim CPU time) (best of three seeds; NFsim 1.14.3 reporting the faster of -cb and -cb -bscb, which differed by under 1.5%, using NFsim’s CPU time against our wall time). Whole-machine runs compared 16 NFsim processes against 256 graph-store trajectories on 16 CPU threads and 65,536 GPU trajectories (32,768 and 16,384 at the two largest sizes; launches of about 5,000 events per trajectory), checking observables against NFsim -cb by Welch’s test. Below the gel point, the on-the-fly rule-level kernel ran 512 TLBR trajectories (750 molecules) and 128 (3,000 molecules) on 16 CPU threads, comparing second-half segment ranges against 16 NFsim -cb -bscb processes (41–64 s CPU time each).

### Statistical comparisons

Simulators and exact distributions were compared via *z*-scores (failure threshold |*z*| *>* 4 unless stated), always reporting test count, largest |*z*| and threshold. Before pSSAlib timings, 400 pSSAlib runs and 20,000 of ours were tested species by species using a rank test for common species and an exact presence test for rare species under a Bonferroni threshold of 0.01*/n*_species_ (closest case: fceri_gamma, *p* = 7.3 × 10*^−^*^5^ versus 8.8 × 10*^−^*^6^ over 1,142 species). Comparisons used 32–400 bngsim replicates on generated networks; for the rule-level kernel on the fly, 16,000 GPU trajectories against 4,000 bngsim runs at five times, and 2,048 CPU trajectories against 64 NFsim runs at one time, with 32–48 BioNetGen SSA runs as referee on discrepancies.

### Identity checks

Fingerprints are SHA-256 hashes of every trajectory’s final counts and event totals, tested over 4,096 trajectories across 3 segments of about 2,000 events on both NVIDIA GPUs and the Apple M5 Pro, plus additional checks of 256–2,000 trajectories per case. The on-the-fly rule-level and pSSAlib identity checks used the math library’s single-precision logarithm in place of the integer logarithm and also matched identically; across 1,000,000 ExMISA trajectories, that logarithm left 99.9996% identical, separating only 4 trajectories.

### Seeds and reproducibility

Every trajectory is seeded through NumPy’s default_rng(seed) with a fixed script seed, ensuring exact reproducibility at each commit; figures are generated by figures/make_figures.py from committed results files.

## Code and data availability

The package, its benchmark and validation scripts and the results files are available at https://github.com/rpdanko/ezgillespz under the University of Pittsburgh’s End User License Agreement for ezgillespz, which permits their use free of charge for non-commercial, educational or research purposes, and the version used in this paper is archived at [Pending: Zenodo DOI]. The models taken from public repositories keep their own licenses, which are listed in the repository.

## Acknowledgments

We thank Alex DiBiasi for his ongoing work on WEBNG and for discussions on the computational cost of weighted-ensemble rare-event sampling in BioNetGen, which motivated this GPU-based stochastic simulation engine. We also thank the other members of the Faeder lab for helpful discussions during the development of ezgillespz.

We thank William S. Hlavacek for bngsim and for the BNGL-Models collection, and for assembling the collection of rule-based models on which the network-free benchmarks draw. We thank the curators and contributors of RuleHub, of the models distributed with RuleMonkey and of the BioModels database (Malik-Sheriff et al., 2020), from which the remaining benchmark models come.

Code, benchmark and validation scripts and drafts of this manuscript were written with the help of AI assistants (Claude, Anthropic; Gemini, Google) working under the authors’ direction. The authors chose the methods, checked every reported number against its results file and take full responsibility for the content.

## Author contributions (CRediT)

**Robin P. Danko:** Conceptualization, Methodology, Software, Validation, Formal analysis, Investigation, Data curation, Visualization, Writing – original draft, Writing – review & editing. **Achyudhan R. Kutuva:** Methodology, Software, Validation, Investigation, Writing – review & editing. **James R. Faeder:** Conceptualization, Methodology, Investigation, Visualization, Supervision, Funding acquisition, Resources, Writing – original draft, Writing – review & editing.

## References

M. Alber, A. Smith, R. Laubenbacher, and R. M. H. Merks. Predictive modeling in biology and medicine: Digital twins and multi-scale modeling. PLoS Computational Biology, 22(6):e1014349, 2026. doi: 10.1371/journal.pcbi.1014349.

S. S. Andrews. Smoldyn: particle-based simulation with rule-based modeling, improved molecular interaction and a library interface. Bioinformatics, 33(5):710–717, 2017. doi: 10.1093/bioinformatics/btw700.

B. R. Angermann, F. Klauschen, A. D. Garcia, T. Prüstel, F. Zhang, R. N. Germain, and M. Meier-Schellersheim. Computational modeling of cellular signaling processes embedded into dynamic spatial contexts. Nature Methods, 9(3):283–289, 2012. doi: 10.1038/nmeth.1861.

M. L. Blinov, J. R. Faeder, B. Goldstein, and W. S. Hlavacek. BioNetGen: software for rule-based modeling of signal transduction based on the interactions of molecular domains. Bioinformatics, 20(17):3289–3291, 2004. doi: 10.1093/bioinformatics/bth378.

M. L. Blinov, J. R. Faeder, J. Yang, B. Goldstein, and W. S. Hlavacek. ‘on-the-fly’ or ‘generate-first’ modeling? Nature Biotechnology, 23(11):1344–1345, 2005. doi: 10.1038/nbt1105-1344.

M. L. Blinov, J. R. Faeder, B. Goldstein, and W. S. Hlavacek. A network model of early events in epidermal growth factor receptor signaling that accounts for combinatorial complexity. BioSystems, 83(2–3):136–151, 2006a. doi: 10.1016/j.biosystems.2005.06.014.

M. L. Blinov, J. Yang, J. R. Faeder, and W. S. Hlavacek. Graph theory for rule-based modeling of biochemical networks. In C. Priami et al., editors, Transactions on Computational Systems Biology VII, volume 4230 of Lecture Notes in Bioinformatics, pages 89–106. Springer, Berlin, 2006b.

A. B. Bortz, M. H. Kalos, and J. L. Lebowitz. A new algorithm for Monte Carlo simulation of Ising spin systems. Journal of Computational Physics, 17(1):10–18, 1975. doi: 10.1016/0021-9991(75)90060-1.

M. Bouhaddou, A. M. Barrette, A. D. Stern, R. J. Koch, M. S. DiStefano, E. A. Riesel, L. C. Santos, A. L. Tan, A. E. Mertz, and M. R. Birtwistle. A mechanistic pan-cancer pathway model informed by multi-omics data interprets stochastic cell fate responses to drugs and mitogens. PLoS Computational Biology, 14(3):e1005985, 2018. doi: 10.1371/journal.pcbi.1005985.

P. Boutillier, M. Maasha, X. Li, H. F. Medina-Abarca, J. Krivine, J. Feret, I. Cristescu, A. G. Forbes, and W. Fontana. The Kappa platform for rule-based modeling. Bioinformatics, 34(13): i583–i592, 2018. doi: 10.1093/bioinformatics/bty272.

W. W. Chen, B. Schoeberl, P. J. Jasper, M. Niepel, U. B. Nielsen, D. A. Lauffenburger, and P. K. Sorger. Input-output behavior of ErbB signaling pathways as revealed by a mass action model trained against dynamic data. Molecular Systems Biology, 5:239, 2009. doi: 10.1038/msb.2008.74.

L. A. Chylek, V. Akimov, J. Dengjel, K. T. G. Rigbolt, B. Hu, W. S. Hlavacek, and B. Blagoev. Phosphorylation site dynamics of early T-cell receptor signaling. PLoS ONE, 9(8):e104240, 2014. doi: 10.1371/journal.pone.0104240.

J. Colvin, M. I. Monine, R. N. Gutenkunst, W. S. Hlavacek, D. D. Von Hoff, and R. G. Posner. RuleMonkey: software for stochastic simulation of rule-based models. BMC Bioinformatics, 11: 404, 2010. doi: 10.1186/1471-2105-11-404.

M. S. Creamer, E. C. Stites, M. Aziz, J. A. Cahill, C. W. Tan, M. E. Berens, H. Han, K. J. Bussey, D. D. Von Hoff, W. S. Hlavacek, and R. G. Posner. Specification, annotation, visualization and simulation of a large rule-based model for ERBB receptor signaling. BMC Systems Biology, 6: 107, 2012. doi: 10.1186/1752-0509-6-107.

V. Danos and C. Laneve. Formal molecular biology. Theoretical Computer Science, 325(1):69–110, 2004.

V. Danos, J. Feret, W. Fontana, and J. Krivine. Scalable simulation of cellular signaling networks. In Programming Languages and Systems (APLAS 2007), volume 4807 of Lecture Notes in Computer Science, pages 139–157. Springer, 2007.

E. J. Deeds, J. Krivine, J. Feret, V. Danos, and W. Fontana. Combinatorial complexity and compositional drift in protein interaction networks. PLoS ONE, 7(3):e32032, 2012. doi: 10.1371/journal.pone.0032032.

R. M. Donovan, A. J. Sedgewick, J. R. Faeder, and D. M. Zuckerman. Efficient stochastic simulation of chemical kinetics networks using a weighted ensemble of trajectories. The Journal of Chemical Physics, 139(11):115105, 2013. doi: 10.1063/1.4821167.

P. Eastman, J. Swails, J. D. Chodera, R. T. McGibbon, Y. Zhao, K. A. Beauchamp, L.-P. Wang, A. C. Simmonett, M. P. Harrigan, C. D. Stern, R. P. Wiewiora, B. R. Brooks, and V. S. Pande. OpenMM 7: rapid development of high performance algorithms for molecular dynamics. PLoS Computational Biology, 13(7):e1005659, 2017. doi: 10.1371/journal.pcbi.1005659.

M. B. Elowitz and S. Leibler. A synthetic oscillatory network of transcriptional regulators. Nature, 403(6767):335–338, 2000. doi: 10.1038/35002125.

C. Erdem, A. Mutsuddy, E. M. Bensman, W. B. Dodd, M. M. Saint-Antoine, M. Bouhaddou, R. C. Blake, S. M. Gross, L. M. Heiser, F. A. Feltus, and M. R. Birtwistle. A scalable, open-source implementation of a large-scale mechanistic model for single cell proliferation and death signaling. Nature Communications, 13:3555, 2022. doi: 10.1038/s41467-022-31138-1.

T. W. Evans, C. S. Gillespie, and D. J. Wilkinson. The SBML discrete stochastic models test suite. Bioinformatics, 24(2):285–286, 2008. doi: 10.1093/bioinformatics/btm566.

J. R. Faeder, W. S. Hlavacek, I. Reischl, M. L. Blinov, H. Metzger, A. Redondo, C. Wofsy, and B. Goldstein. Investigation of early events in Fc*ε*RI-mediated signaling using a detailed mathematical model. The Journal of Immunology, 170(7):3769–3781, 2003.

J. R. Faeder, M. L. Blinov, B. Goldstein, and W. S. Hlavacek. Combinatorial complexity and dynamical restriction of network flows in signal transduction. Systems Biology, 2(1):5–15, 2005. doi: 10.1049/sb:20045031.

J. R. Faeder, M. L. Blinov, and W. S. Hlavacek. Rule-based modeling of biochemical systems with BioNetGen. In Systems Biology, volume 500 of Methods in Molecular Biology, pages 113–167. Humana Press, 2009. doi: 10.1007/978-1-59745-525-1_5.

J.-L. Faulon and A. G. Sault. Stochastic generator of chemical structure. 3. Reaction network generation. Journal of Chemical Information and Computer Sciences, 41(4):894–908, 2001. doi: 10.1021/ci000327y.

F. Fröhlich, T. Kessler, D. Weindl, A. Shadrin, L. Schmiester, H. Hache, A. Muradyan, M. Schütte, J.-H. Lim, M. Heinig, F. J. Theis, H. Lehrach, C. Wierling, B. Lange, and J. Hasenauer. Efficient parameter estimation enables the prediction of drug response using a mechanistic pan-cancer pathway model. Cell Systems, 7(6):567–579.e6, 2018. doi: 10.1016/j.cels.2018.10.013.

T. S. Gardner, C. R. Cantor, and J. J. Collins. Construction of a genetic toggle switch in *Escherichia coli*. Nature, 403(6767):339–342, 2000. doi: 10.1038/35002131.

D. T. Gillespie. Exact stochastic simulation of coupled chemical reactions. The Journal of Physical Chemistry, 81(25):2340–2361, 1977. doi: 10.1021/j100540a008.

B. Goldstein and A. S. Perelson. Equilibrium theory for the clustering of bivalent cell surface receptors by trivalent ligands. application to histamine release from basophils. Biophysical Journal, 45(6):1109–1123, 1984. doi: 10.1016/S0006-3495(84)84259-9.

A. Gupta and P. Mendes. An overview of network-based and -free approaches for stochastic simulation of biochemical systems. Computation, 6(1):9, 2018. doi: 10.3390/computation6010009.

M. J. Hallock, J. E. Stone, E. Roberts, C. Fry, and Z. Luthey-Schulten. Simulation of reaction diffusion processes over biologically relevant size and time scales using multi-GPU workstations. Parallel Computing, 40(5–6):86–99, 2014. doi: 10.1016/j.parco.2014.03.009.

L. A. Harris, J. S. Hogg, and J. R. Faeder. Compartmental rule-based modeling of biochemical systems. In Proceedings of the 2009 Winter Simulation Conference, pages 908–919, 2009.

R. Henry. crn-jax: Chemical reaction networks in JAX—a GPU-optimized Gillespie/SSA library, version 0.3.1. https://github.com/robinhenry/crn-jax, 2026.

E. M. Herrera Machado, J. L. Andersen, R. Fagerberg, C. Flamm, D. Merkle, and P. F. Stadler. Rule-based Gillespie simulation of chemical systems. arXiv:2509.01504, 2025.

W. S. Hlavacek. bngsim: embeddable simulation engine for BioNetGen reaction networks, version 0.16.0. Software, Los Alamos National Laboratory (LANL open-source release O5098), https://github.com/lanl/bngsim, 2026.

W. S. Hlavacek, J. R. Faeder, M. L. Blinov, A. S. Perelson, and B. Goldstein. The complexity of complexes in signal transduction. Biotechnology and Bioengineering, 84(7):783–794, 2003.

W. S. Hlavacek, J. R. Faeder, M. L. Blinov, R. G. Posner, M. Hucka, and W. Fontana. Rules for modeling signal-transduction systems. Science’s STKE, 2006(344):re6, 2006.

J. S. Hogg, L. A. Harris, L. J. Stover, N. S. Nair, and J. R. Faeder. Exact hybrid particle/population simulation of rule-based models of biochemical systems. PLoS Computational Biology, 10(4): e1003544, 2014. doi: 10.1371/journal.pcbi.1003544.

S. Hoops, S. Sahle, R. Gauges, C. Lee, J. Pahle, N. Simus, M. Singhal, L. Xu, P. Mendes, and U. Kummer. COPASI—a COmplex PAthway SImulator. Bioinformatics, 22(24):3067–3074, 2006. doi: 10.1093/bioinformatics/btl485.

C. Y. Huang and J. E. Ferrell. Ultrasensitivity in the mitogen-activated protein kinase cascade. Proceedings of the National Academy of Sciences of the United States of America, 93(19):10078– 10083, 1996. doi: 10.1073/pnas.93.19.10078.

G. A. Huber and S. Kim. Weighted-ensemble Brownian dynamics simulations for protein association reactions. Biophysical Journal, 70(1):97–110, 1996. doi: 10.1016/S0006-3495(96)79552-8.

M. Hucka, A. Finney, H. M. Sauro, H. Bolouri, J. C. Doyle, H. Kitano, et al. The systems biology markup language (SBML): a medium for representation and exchange of biochemical network models. Bioinformatics, 19(4):524–531, 2003. doi: 10.1093/bioinformatics/btg015.

A. Husar, M. Ordyan, G. C. Garcia, J. G. Yancey, A. S. Saglam, J. R. Faeder, T. M. Bartol, M. B. Kennedy, and T. J. Sejnowski. MCell4 with BioNetGen: a Monte Carlo simulator of rule-based reaction-diffusion systems with Python interface. PLoS Computational Biology, 20(4):e1011800, 2024. doi: 10.1371/journal.pcbi.1011800.

B. N. Kholodenko. Negative feedback and ultrasensitivity can bring about oscillations in the mitogen-activated protein kinase cascades. European Journal of Biochemistry, 267(6):1583–1588, 2000. doi: 10.1046/j.1432-1327.2000.01197.x.

T. Kimpson, M. B. Flegg, and J. A. Flegg. Reduced-precision stochastic simulation for mathematical biology. arXiv:2605.00479, 2026.

M. Kochańczyk, P. Kocieniewski, E. Kozłowska, J. Jaruszewicz-Błońska, B. Sparta, M. Pargett, J. G. Albeck, W. S. Hlavacek, and T. Lipniacki. Relaxation oscillations and hierarchy of feedbacks in MAPK signaling. Scientific Reports, 7:38244, 2017. doi: 10.1038/srep38244.

I. Komarov and R. M. D’Souza. Accelerating the Gillespie exact stochastic simulation algorithm using hybrid parallel execution on graphics processing units. PLoS ONE, 7(11):e46693, 2012. doi: 10.1371/journal.pone.0046693.

T. Köster, P. Henning, and A. M. Uhrmacher. Potential based, spatial simulation of dynamically nested particles. BMC Bioinformatics, 20:607, 2019. doi: 10.1186/s12859-019-3092-y.

T. Köster, L. Herrmann, P. Andelfinger, and A. M. Uhrmacher. GPU-accelerated simulation ensembles of stochastic reaction networks. In Proceedings of the 2022 Winter Simulation Conference, pages 2570–2581. IEEE, 2022. doi: 10.1109/WSC57314.2022.10015448.

S. K. Lam, A. Pitrou, and S. Seibert. Numba: a LLVM-based Python JIT compiler. In Proceedings of the Second Workshop on the LLVM Compiler Infrastructure in HPC, pages 1–6. ACM, 2015. doi: 10.1145/2833157.2833162.

S. Le Grand, A. W. Götz, and R. C. Walker. SPFP: speed without compromise—a mixed precision model for GPU accelerated molecular dynamics simulations. Computer Physics Communications, 184(2):374–380, 2013. doi: 10.1016/j.cpc.2012.09.022.

D. Lemire. Fast random integer generation in an interval. ACM Transactions on Modeling and Computer Simulation, 29(1):3, 2019. doi: 10.1145/3230636.

P. A. W. Lewis and G. S. Shedler. Simulation of nonhomogeneous Poisson processes by thinning. Naval Research Logistics Quarterly, 26(3):403–413, 1979. doi: 10.1002/nav.3800260304.

H. Li and L. Petzold. Efficient parallelization of the stochastic simulation algorithm for chemically reacting systems on the graphics processing unit. International Journal of High Performance Computing Applications, 24(2):107–116, 2010. doi: 10.1177/1094342009106066.

Y. T. Lin, S. Feng, and W. S. Hlavacek. Scaling methods for accelerating kinetic Monte Carlo simulations of chemical reaction networks. The Journal of Chemical Physics, 150(24):244101, 2019. doi: 10.1063/1.5096774.

L. Lok and R. Brent. Automatic generation of cellular reaction networks with Moleculizer 1.0. Nature Biotechnology, 23(1):131–136, 2005. doi: 10.1038/nbt1054.

T. E. Loman, Y. Ma, V. Ilin, S. Gowda, N. Korsbo, N. Yewale, C. Rackauckas, and S. A. Isaacson. Catalyst: Fast and flexible modeling of reaction networks. PLoS Computational Biology, 19(10): e1011530, 2023. doi: 10.1371/journal.pcbi.1011530.

C. F. Lopez, J. L. Muhlich, J. A. Bachman, and P. K. Sorger. Programming biological models in Python using PySB. Molecular Systems Biology, 9:646, 2013.

R. S. Malik-Sheriff, M. Glont, T. V. N. Nguyen, K. Tiwari, M. G. Roberts, A. Xavier, et al. BioModels—15 years of sharing computational models in life science. Nucleic Acids Research, 48 (D1):D407–D415, 2020. doi: 10.1093/nar/gkz1055.

N. I. Markevich, J. B. Hoek, and B. N. Kholodenko. Signaling switches and bistability arising from multisite phosphorylation in protein kinase cascades. Journal of Cell Biology, 164(3):353–359, 2004. doi: 10.1083/jcb.200308060.

S. Mauch and M. Stalzer. Efficient formulations for exact stochastic simulation of chemical systems. IEEE/ACM Transactions on Computational Biology and Bioinformatics, 8(1):27–35, 2011. doi: 10.1109/TCBB.2009.47.

M. Meier-Schellersheim, X. Xu, B. Angermann, E. J. Kunkel, T. Jin, and R. N. Germain. Key role of local regulation in chemosensing revealed by a new molecular interaction-based modeling method. PLoS Computational Biology, 2(7):e82, 2006. doi: 10.1371/journal.pcbi.0020082.

F. Mottes, Q.-Z. Zhu, and M. P. Brenner. Gradient-based optimization of exact stochastic kinetic models, 2026. URL https://arxiv.org/abs/2601.14183.

M. Neri and D. Mestivier. An efficient GPU acceptance-rejection algorithm for the selection of the next reaction to occur for stochastic simulation algorithms. arXiv:1404.0027, 2014.

O. Ostrenko, P. Incardona, R. Ramaswamy, L. Brusch, and I. F. Sbalzarini. pSSAlib: the partial-propensity stochastic chemical network simulator. PLoS Computational Biology, 13(12):e1005865, 2017. doi: 10.1371/journal.pcbi.1005865.

M. Overton. Fast, high-quality, parallel random-number generators: comparing implementations. Dr. Dobb’s Journal, http://www.drdobbs.com/tools/fast-high-quality-parallel-random-number/231000484, 2011.

A. Parvez and Z. Luthey-Schulten. Bigger networks, more trajectories: Scaling exact stochastic simulation on GPUs through sparse storage and a warp-ary propensity tree. Research Poster, SC26: International Conference for High Performance Computing, Networking, Storage and Analysis, 2026.

J. C. Pino, M. Prugger, A. L. R. Lubbock, L. A. Harris, and C. F. Lopez. Accelerated simulations of chemical reaction systems using the stochastic simulation algorithm on GPUs. bioRxiv 2020.02.14.948612, 2020.

R. Ramaswamy. *Partial-propensity simulation algorithms for stochastic chemical kinetics and the role of fluctuations in mesoscopic reaction systems*. PhD thesis, ETH Zurich, 2011. Diss. ETH No. 20105.

R. Ramaswamy, N. González-Segredo, and I. F. Sbalzarini. A new class of highly efficient exact stochastic simulation algorithms for chemical reaction networks. The Journal of Chemical Physics, 130(24):244104, 2009. doi: 10.1063/1.3154624.

A. S. Saglam and J. R. Faeder. WEBNG: a templating tool for weighted ensemble sampling of rule-based models. bioRxiv 2022.10.28.514312, 2022.

L. Salwinski and D. Eisenberg. In silico simulation of biological network dynamics. Nature Biotechnology, 22(8):1017–1019, 2004.

F. Schlögl. Chemical reaction models for non-equilibrium phase transitions. Zeitschrift für Physik, 253(2):147–161, 1972. doi: 10.1007/BF01379769.

B. Schoeberl, C. Eichler-Jonsson, E. D. Gilles, and G. Müller. Computational modeling of the dynamics of the MAP kinase cascade activated by surface and internalized EGF receptors. Nature Biotechnology, 20(4):370–375, 2002. doi: 10.1038/nbt0402-370.

T. P. Schulze. Efficient kinetic Monte Carlo simulation. Journal of Computational Physics, 227(4): 2455–2462, 2008. doi: 10.1016/j.jcp.2007.10.021.

SciML. JumpProcesses.jl: GPU kernel for SSAStepper, pull request 499, released in version 9.31.0. Software, https://github.com/SciML/JumpProcesses.jl/pull/499, 2026.

A. Slepoy, A. P. Thompson, and S. J. Plimpton. A constant-time kinetic Monte Carlo algorithm for simulation of large biochemical reaction networks. The Journal of Chemical Physics, 128: 205101, 2008. doi: 10.1063/1.2919546.

M. W. Sneddon, J. R. Faeder, and T. Emonet. Efficient modeling, simulation and coarse-graining of biological complexity with NFsim. Nature Methods, 8(2):177–183, 2011. doi: 10.1038/nmeth.1546.

V. H. Thanh, C. Priami, and R. Zunino. Efficient rejection-based simulation of biochemical reactions with stochastic noise and delays. The Journal of Chemical Physics, 141:134116, 2014. doi: 10.1063/1.4896985.

M. J. Tse, B. K. Chu, C. P. Gallivan, and E. L. Read. Rare-event sampling of epigenetic landscapes and phenotype transitions. PLoS Computational Biology, 14(8):e1006336, 2018. doi: 10.1371/journal.pcbi.1006336.

J. M. G. Vilar and L. Saiz. Exact discrete stochastic simulation with deep-learning-scale gradient optimization. Advanced Science, 13(52):e76297, 2026. doi: 10.1002/advs.76297.

J. M. G. Vilar, H. Y. Kueh, N. Barkai, and S. Leibler. Mechanisms of noise-resistance in genetic oscillators. Proceedings of the National Academy of Sciences of the United States of America, 99 (9):5988–5992, 2002. doi: 10.1073/pnas.092133899.

C. Welsh, J. Xu, L. Smith, M. König, K. Choi, and H. M. Sauro. libRoadRunner 2.0: a high performance SBML simulation and analysis library. Bioinformatics, 39(1):btac770, 2023. doi: 10.1093/bioinformatics/btac770.

J. Yang and W. S. Hlavacek. The efficiency of reactant site sampling in network-free simulation of rule-based models for biochemical systems. Physical Biology, 8(5):055009, 2011. doi: 10.1088/1478-3975/8/5/055009.

J. Yang, M. I. Monine, J. R. Faeder, and W. S. Hlavacek. Kinetic Monte Carlo method for rule-based modeling of biochemical networks. Physical Review E, 78:031910, 2008.

M. C. Zwier, J. L. Adelman, J. W. Kaus, A. J. Pratt, K. F. Wong, N. B. Rego, E. Suárez, S. Lettieri, D. W. Wang, M. Grabe, D. M. Zuckerman, and L. T. Chong. WESTPA: an interoperable, highly scalable software package for weighted ensemble simulation and analysis. Journal of Chemical Theory and Computation, 11(2):800–809, 2015. doi: 10.1021/ct5010615.

